# Age-Dependent Nuclear to cytoplasmic Redistribution of RNA-Binding Proteins Links Aging to ALS Pathogenesis

**DOI:** 10.64898/2026.12.25.776744

**Authors:** Alexandra V. Jürs, Christiane Hartmann, Barbara Szewczyk, Muriel Knobloch, Andreas Hermann

## Abstract

Nucleocytoplasmic transport (NCT) maintains cellular compartmentalization and is essential for gene expression, RNA processing and stress responses. Its dysregulation is a hallmark of neurodegenerative diseases such as amyotrophic lateral sclerosis (ALS), where impaired transport drives cytoplasmic mislocalization of RNA-binding proteins (RBPs). NCT impairment has also been linked to physiological aging, suggesting a mechanistic convergence between aging and neurodegeneration. To investigate this connection, we profiled nuclear and cytoplasmic protein distribution by unbiased spatial proteomics in human dermal fibroblasts derived from healthy young, mid-age and old donors. Proteins redistributed from nucleus to cytoplasm with age were particularly enriched for RBPs and for RNA metabolism, protein homeostasis, and neurodegenerative disease pathways. We then extended this analysis to fibroblasts in which nucleocytoplasmic localization is compromised at a defined level: the nuclear lamina in Hutchinson-Gilford progeria syndrome (HGPS), the nuclear pore in C9orf72-ALS, and the cargo targeting signal in FUS-ALS. While aging and HGPS were associated with a broad cytoplasmic mislocalization of RBPs, FUS-ALS fibroblasts showed mislocalization of FUS alone, and C9orf72-ALS fibroblasts a broad but distinct pattern affecting TDP-43 and further RBPs while sparing FUS and EWSR1. A nuclear transport reporter assay nevertheless revealed NCT impairment in all four conditions, including FUS-ALS, identifying impaired transport as a shared feature of aging and neurodegeneration on which condition-specific RBP patterns are superimposed. Our results suggest that age-associated loss of nuclear to cytoplasmic compartmentalization constitutes a general mechanism of aging that predisposes to RBP-associated diseases and represents a promising therapeutic target.

## 1 Introduction

Nucleocytoplasmic transport (NCT) is a fundamental process that ensures the regulated exchange of proteins and RNA between the nucleus and cytoplasm via nuclear pore complexes (NPCs). This tightly controlled mechanism maintains compartmentalization and cellular homeostasis, enabling essential functions such as gene expression, RNA processing including splicing, and stress response. NCT is mediated by nuclear transport receptors, including importins and exportins, which recognize specific localization signals and drive bidirectional transport through the Ran GTPase cycle. Loss of this compartmentalization has emerged as a recurring feature of neurodegenerative disease, where RNA-binding proteins (RBPs) that normally shuttle between both compartments accumulate aberrantly in the cytoplasm [1]. Their constitutive shuttling renders RBPs particularly dependent on an intact transport machinery, and thus particularly susceptible to its decline.

During physiological aging, the nuclear envelope and NPCs become increasingly vulnerable, as reduced expression of transport factors, oxidative stress, and genomic instability converge on NCT impairment and cytoplasmic mislocalization of RBPs [2]. However, which step of the transport axis is primarily affected in physiological aging, and whether the resulting redistribution resembles that of genetically defined disease, has not been systematically addressed. Monogenetic diseases with a defined primary defect provide a means to dissect where along this pathway transport fails.

FUS, a member of the FET family (FUS, EWSR1, TAF15), participates in transcription, RNA splicing, RNA transport, translation regulation, and DNA repair [3,4]. Mutations affecting its nuclear localization sequence lead to cytoplasmic aggregation, a key pathological feature in ALS [5,6]. As these mutations affect the import signal rather than the transport machinery, FUS-ALS represents a condition in which the primary lesion lies at the level of cargo recognition. Beyond the FUS mislocalization itself, FUS-ALS models show altered nuclear pore composition and reduced nuclear import capacity [7]. Similarly, hexanucleotide (G4C2) repeat expansions in C9orf72 represent the most common genetic cause of ALS and FTD [8]. The repeat expansion directly compromises NCT, e.g. through sequestration of transport factors such as RanGAP1 by repeat RNA and interference of dipeptide repeat proteins with the NPC [9,10]. In C9orf72 patient-derived neurons, a reduction of specific scaffold nucleoporins initiated by loss of POM121 further alters NPC composition and RAN localization [11], placing the primary lesion at the pore and its regulators rather than at the cargo. In contrast to FUS-ALS, C9orf72-ALS is characterized by cytoplasmic mislocalization and aggregation of TDP-43, the predominant pathology in the vast majority of ALS cases [12]. Thus, in both FUS- and C9orf72-ALS, RBPs mislocalize to the cytoplasm, combining loss of nuclear RNA processing with cytoplasmic gain of function, and aberrant cytoplasmic assemblies can in turn sequester transport factors and further compromise NCT [13].

Hutchinson-Gilford Progeria Syndrome (HGPS) is a rare genetic disorder caused by a point mutation in *LMNA*, resulting in a truncated lamin A isoform, progerin [14]. Progerin disrupts the nuclear lamina, causing nuclear abnormalities, altered chromatin organization, defective DNA repair, and compromised NCT [15,16]. In HGPS cells, this structural defect of the nuclear envelope is accompanied by a disrupted Ran gradient with reduced nuclear import and export efficiency and mislocalization of RBPs [15,17]. HGPS thus provides a condition in which the primary lesion resides in the nuclear envelope upstream of both the pore and its cargo.

The convergence of NCT dysfunction in aging and neurodegeneration suggests a shared pathomechanism driving RBP aggregation, disrupted RNA metabolism, and neuronal vulnerability. Cytoplasmic RBP assemblies are closely lineked to stress granules, which are typically dynamic and protective but become abnormally persistent in disease states, contributing to protein aggregation and inflammation [18].

Here, we systematically examine the interplay between aging, NCT dysfunction, and RBP mislocalization using an unbiased spatial proteomic approach to characterize nuclear and cytoplasmic protein distribution in human fibroblasts across the aging spectrum. We identify distinct age-dependent protein clusters, in which cytoplasmically relocalized RBPs were enriched for RNA metabolism and neurodegenerative disease pathways. Extending this approach to FUS-ALS, C9orf72-ALS, and HGPS fibroblasts – in which transport is compromised at the level of cargo recognition, at the nuclear pore, and at the nuclear envelope, respectively - we find comparable NCT impairment despite distinct RBP mislocalization patterns, implicating disrupted NCT as a shared mechanism linking physiological and pathological aging. These findings position NCT dysfunction as a central driver in age-related neurodegeneration, particularly ALS.

## 2 Material and Methods

### 2.1 Cell Culture

Human dermal fibroblasts from different age groups, HGPS patients, and ALS patients carrying *FUS* or *C9orf72* mutations (Table 1) were purchased from the NIGMS Human Genetic Cell Repository (Coriell Institute for Medical Research), the Progeria Research Foundation (PRF) Cell and Tissue Bank or established as previously described [19]. Cells were maintained in DMEM-GlutaMAX supplemented with 15% FBS and 100 μg/mL penicillin/streptomycin. Cultures were grown in ventilated 75 cm² culture flasks at 37°C with 5% CO₂ and passaged following trypsinization with 0.25% trypsin-EDTA. Culture medium was refreshed every 2-3 days. All reagents and materials are provided in Suppl. Table 1.

**Table 1:** Human fibroblast cell lines with donor characteristics and experimental application overview.

| **Donor ID** | **Cell line (Cori-ell ID/ PRFID)<sup>1</sup>** | **Prote-ome ID** | **Age at biopsy** | **Sex** | **Mutation** | **Proteo-mics** | **IF** | **Shuttle Assay** |
|---|---|---|---|---|---|---|---|---|
| **Donor 1** | Young 1 (GM00041) | C1/N1 | 3 mo | f | WT | + | + | - |
| **Donor 2** | Young 2 (GM05659) | C2/N2 | 1 y | m | WT | + | + | + |
| **Donor 3** | Young 3 (AG07095) | C3/N3 | 2 y | m | WT | + | + | + |
| **Donor 4** | Young 4 (GM00498) | - | 3 y | m | WT | - | + | + |
| **Donor 5** | Young 5 (GM00038) | - | 9 y | f | WT | - | + | - |
| **Donor 6** | Mid-age 1 | C4/N4 | 25 y | f | WT | +* | - | - |
| **Donor 7** | Mid-age 2 | C5/N5 | 28 y | f | WT | + | - | - |
| **Donor 8** | Mid-age 3 | - | 34 y | m | WT | - | + | + |
| **Donor 9** | Mid-age 4 | C6/N6 | 36 y | m | WT | + | - | - |
| **Donor 10** | Mid-age 5 (GM01653) | - | 37 y | m | WT | - | + | + |
| **Donor 11** | Mid-age 6 | - | 48 y | f | WT | - | + | + |
| **Donor 12** | Mid-age 7 (GM23251-4) | - | 50 y | f | WT | - | + | - |
| **Donor 13** | Old 1 (GM09918) | C7/N7 | 75 y | m | WT | + | + | + |
| **Donor 14** | Old 2 (GM01706) | C8/N8 | 80 y | f | WT | + | + | + |
| **Donor 15** | Old 3 (GM03525) | - | 80 y | f | WT | - | + | - |
| **Donor 16** | Old 4 (AG09602) | C9/N9 | 92 y | f | WT | + | + | + |
| **Donor 17** | Old 5 (AG04059) | - | 96 y | m | WT | - | + | - |
| **HGPS 1** | HGP0003 (HGADFN003) | - | 2 y | m | LMNA G608G | - | + | + |
| **HGPS 2** | HGP178 (HGADFN178) | - | 6 y | f | LMNA G608G | - | + | + |
| **HGPS 3** | HGP188 (HGADFN188) | - | 2 y | f | LMNA G608G | - | + | + |
| **FUS-ALS 1** | FUS 1 | - | 20 y | m | FUS D502Tfs*34 | - | + | + |
| **FUS-ALS 2** | FUS 2 | - | 58 y | f | FUS R521C | - | + | + |
| **FUS-ALS 3** | FUS 3 | - | 65 y | f | FUS R521L | - | + | + |
| **C9orf72-ALS 1** | C9orf72 1 | - | 51 y | m | C9orf72 (G4C2)>50 | - | + | + |
| **C9orf72-ALS 2** | C9orf72 2 | - | 58 y | f | C9orf72 (G4C2)>50 | - | + | + |
| **C9orf72-ALS 3** | C9orf72 3 | - | 68 y | f | C9orf72 (G4C2)>50 | - | + | + |

Abbreviations: f, female; m, male; mo, months; y, years; +, performed; -, not performed; WT, wild-type.
<sup>1</sup>Coriell or Progeria Research Foundation (PRF) IDs provided where available. Cell lines without these IDs were established in our laboratory as described in Methods.
\*Outlier, therefore excluded from final proteomics analysis

### 2.2 Nuclear and cytoplasmic fractionation

Nuclear and cytoplasmic fractionation was performed as previously described [20]. Fibroblasts were cultured in uncoated 10 cm plates to 70-80% confluency. All steps were performed on ice unless stated otherwise. Cells were washed three times with ice-cold PBS, scraped off of the dish surface, and pelleted by brief centrifugation. Pellets were resuspended in 750 μl ice-cold 0.1% NP-40 in PBS. To ensure thorough mixing, the suspension was pipetted up and down five times. Centrifugation was repeated twice to enhance pellet visibility. The supernatant (cytoplasmic fraction) was carefully transferred to a separate tube and stored at −80°C. The nuclear pellet was washed twice with ice-cold 0.1% NP-40 in PBS, and after centrifugation resuspended in 200 μl nuclear lysis buffer (9.5 ml PBS, 0.1% NP-40, 2% SDS, 10 mM TCEP, 40 mM CAA, 1X complete protease inhibitor cocktail) at RT. Samples were sonicated (30 sec, 40% amplitude, 1 sec on/ off cycles, RT), incubated (95°C, 10 min), and stored at −80°C. All reagents and materials are listed in Suppl. Table 1.

### 2.3 Mass spectrometry

For proteome analysis, mass spectrometry data was acquired in centroid mode on an Orbitrap Fusion Lumos mass spectrometer hyphenated to an easy-nLC 1200 nano High Performance Liquid Chromatography (HPLC) system using a nanoFlex ion source (ThermoFisher Scientific) applying a spray voltage of 2.6 kV with the transfer tube heated to 300°C and a funnel RF of 30%. Internal mass calibration was enabled (lock mass 445.12003 m/z). Peptides were resuspended in a 2% (vol/vol) acetonitrile/1% (vol/vol) formic acid solution and separated on a self-made, 32 cm long, 75 μm ID fused-silica column, packed in house with 1.9 μm C18 particles (ReproSil-Pur, Dr. Maisch) and heated to 50°C using an integrated column oven (Sonation). HPLC solvents consisted of 0.1% (vol/vol) Formic acid in water (Buffer A) and 0.1% (vol/vol) Formic acid, 80% (vol/vol) acetonitrile in water (Buffer B). A synchronous precursor selection (SPS) multi-notch MS3 method was used in order to minimize ratio compression as previously described [21]. Individual peptide fractions were eluted by a non-linear gradient from 7 to 40% B over 90 min followed by a stepwise increase to 95% B in 6 min which was held for another 9 min. Full scan MS spectra (350-1400 m/z) were acquired with a resolution of 120,000 at m/z 200, maximum injection time of 100 ms and Automatic Gain Control (AGC) target value of 4 × 105. The 20 most intense precursors with a charge state between 2 and 5 per full scan were selected for fragmentation (“Top 20”) and isolated with a quadrupole isolation window of 0.7 Th. MS2 scans were performed in the Ion trap (Turbo) using a maximum injection time of 86 ms, AGC target value of 1.5 x104 and fragmented using Collision-Induced Dissociation (CID) with a normalized collision energy (NCE) of 35%. SPS-MS3 scans for quantification were performed on the 10 most intense MS2 fragment ions with an isolation window of 0.7 Th (MS) and 2 m/z (MS2). Ions were fragmented using Higher-energy Collisional Dissociation (HCD) with an NCE of 65% and analyzed in the Orbitrap with a resolution of 50,000 at m/z 200, scan range of 110-500 m/z, AGC target value of 1.0 x105 and a maximum injection time of 86 ms. Repeated sequencing of already acquired precursors was limited by setting a dynamic exclusion of 45 s and 7 ppm and advanced peak determination was deactivated.

For data analysis, raw data was analyzed with Proteome Discoverer 2.4 (Thermo Fisher Scientific). Spectra were selected using default settings and database searches performed using the SequestHT node in Proteome Discoverer. Database searches were performed against a trypsin-digested *Homo sapiens* SwissProt database and FASTA files of common contaminants (‘contaminants.fasta’ provided with MaxQuant) for quality control. In addition to standard dynamic (Oxidation on methionines) and static (Carbamidomethylation on cysteins) modifications, TMT-labelling of N-termini and lysines were set as static modifications. False discovery rates (FDR) were controlled using Percolator (< 1% FDR on Peptide-Spectrum Match (PSM) level). Only PSMs with a signal-to-noise above 10, as well as at least 50% SPS-matches derived from unique peptides were used for protein quantification after summed intensity normalized, followed by internal reference scaling [22]. Only high confident proteins (combined q-value <0.01) were used for downstream analyses. Protein data were used to perform clustering analysis (fuzzy C means) with R package mFuzz (v.2.50.0) [23]. The number of clusters was set to four. Proteins were assigned to the different cluster groups based on cluster membership greater than or equal to 0.7 for each cluster. Gene Ontology (GO) enrichment analysis was performed on each cluster group using the enrichR package (v3.2) in R (v4.3.0). UniProt IDs were converted to gene symbols using the org.Hs.eg.db Bioconductor package. GO enrichments were analyzed against the GO Biological Process 2025 database, and results were visualized with the R package ggplot2 (v.3.3.3). Statistical significance was determined using the hypergeometric test with Benjamini-Hochberg correction for multiple testing (FDR < 0.05). Significance values are displayed as −log₁₀ (FDR) for visualization purposes. All proteins identified by mass spectrometry were used as a custom background for GO enrichment analysis.

### 2.4 Gene ontology (GO) and pathway enrichment analysis of shifted proteins

Gene set enrichment analysis was performed using the enrichR (v3.2) in R (v4.3.0). Gene symbols of proteins showing nucleus-to-cytoplasm or cytoplasm-to-nucleus translocation were analyzed separately against the human genome background using Gene Ontology (GO) Biological Process 2025, GO Cellular Component 2025, GO Molecular Function 2025, KEGG 2021 Human, and Reactome Pathways 2024. Statistical significance was determined by Fisher’s exact test with Benjamini-Hochberg correction, and terms with adjusted p-values (FDR) < 0.05 were considered significant (Supplementary Table 4). The top 12 enriched terms per database were visualized as bar charts, with bar length representing −log₁₀(adjusted p-value) (supplementary Figure 2). For Figure 4A, representative significant terms were selected and grouped by functional theme. To resolve the proteins underlying these terms, all nucleus-to-cytoplasm translocating proteins annotated as RNA-binding (GO:0003723) or assigned to the RNA processing and RNA transport terms shown in Figure 4A were displayed together with their term membership. Proteins with primarily mitochondrial or structural functions were excluded. Nucleoporins and nuclear transport receptors were additionally included based on UniProt annotation, and proteins were grouped by functional class according to UniProt (Figure 4B). Figures were generated with ggplot2 (v3.4.0), cowplot (v1.1.1) and assembled in Inkscape (v1.4).

### 2.5 Annotation of transport routes and figure generation

The mislocalized proteins were annotated for their nucleocytoplasmic transport route using the supplementary cargo data of Kimura et al. (2017), which provides literature reports, in vitro binding and PY-NLS and RS-domain annotations for twelve transport receptors, together with molecular masses and NLS annotations from UniProt; associations reported by Mackmull et al. (2017) were used as supporting screen-level evidence only. Each protein received a single route by a fixed priority cascade: published study, curated structural category (not nuclear-resident, nuclear pore or envelope component, transport receptor itself), direct in vitro binding, RS domain, membership in a complex imported as an assembled unit, PY-NLS, predicted or inferred NLS, screen hit without assignable route, mass below 40 kDa without any annotated signal, and unknown. The structural categories were curated manually and deliberately ranked above the sequence-based steps, so that a weak motif annotation could not override an established localization. As the cargo resource does not distinguish import from export in its citation field, all entries assigned by a published study were checked individually for transport direction; one protein (EIF1AX) was reannotated as an Importin-13 export cargo. A separate flag marks proteins within the passive-diffusion mass range (<40 kDa), independent of the assigned route. Figures were generated directly from this table; in the receptor-level panel proteins were counted once per annotated receptor, so that the sum exceeds the number of proteins, and Transportin-1 and Transportin-2 were merged because they are not annotated independently in the source data. Annotation and figures were produced in R4.4.3 (readxl, dplyr, tidyr, ggplot2, patchwork, ggforce). The complete annotation is provided as Supplementary Table 5.

### 2.6 Immunofluorescence staining

For immunofluorescence staining, cells were seeded at 1 × 10^5^ cells/ well in an 8-well μ-slide (Suppl. Table 1) and incubated for 24h or 48h prior to fixation. Cells were fixed with 4% ice-cold paraformaldehyde (PFA, 10 min, 37°C), permeabilized with 0.2% Triton X-100 (10 min, RT) and blocked with Blocking Buffer (Suppl. Table 1) for 1h at RT. Primary antibodies (Suppl. Table 2) were applied overnight at 4°C, followed by three washing steps (5 min each) with TBS-T, and secondary antibodies (Suppl. Table 2) incubation (1.5h, RT). After washing, nuclei were stained with DAPI Fluoromount-G (Suppl. Table 1). Imaging was conducted using an LSM900 confocal microscope (Zeiss) with optical sectioning, using a 20x objective. Nuclear and cytoplasmic fluorescence intensities of the respective RBPs were quantified using FiJi ImageJ (version 2.16.0/1.54p). Segmentation was performed using binarized DAPI (nucleus) and vimentin (cytoplasm) staining. For N/C ratios, the mean background fluorescence was subtracted from the mean nuclear and cytoplasmic intensities, and ratios were calculated for each image using Microsoft Excel (version 16.100.1). As a measure of protein expression, the corrected total cell fluorescence (CTCF = integrated density – [area × mean background fluorescence]) was determined for the whole cell and normalized to the total cell area. Per condition (young, mid-age, old, HGPS, FUS-ALS, and C9orf72-ALS), ≥ 175 cells were analyzed using ≥3 independent cell lines with ≥3 seedings. Statistical analysis was performed using cell line and replicate means as independent data points. The used reagents and materials are listed in Suppl. Table 1.

### 2.7 Nucleocytoplasmic shuttle assay

Lenti-associated viruses (LAV) were produced by seeding 8×10^6^ HEK293t cells on a 10 cm Petri dish and transfecting them the next day using Lipofectamin^TM^2000 with 1800 ng of psPAX2 (gift from Didier Trono; Addgene plasmid #12260), 200 ng VSV-G (gift from Akitsu Hotta; Addgene plasmid #138479) and 2000 ng NLS-tdTomato-NES (gift from Jeffrey Rothstein; Addgene plasmid #112579). Medium was changed 18 h later and LAVs were harvested 48 h and 72h after transfection by centrifugation (1250 rpm, 5 min) and filtration (45 μm) of the medium.

For the tdTomato shuttle assay, fibroblasts (1 × 10⁵ cells/well) were seeded in an 8-well µ-slide and incubated for 48h. Cells were transduced with NLS-tdTomato-NES LAVs with 8 µg/ml Polybrene. After 24 h, medium was changed and cells were incubated for another 48h before fixation, permeabilization, and IF for vimentin as described above. Treatment with Leptomycin B (20 nM, 3 h) and Importazole (10 µM, 3 h) was applied as a positive assay control immediately before fixation. Nuclear and cytoplasmic tdTomato fluorescence intensity was quantified using FiJi ImageJ (version 2.16.0/1.54p). Segmentation was performed using binarized DAPI (nucleus) and vimentin (cytoplasm) staining, followed by background correction. N/C ratios were calculated for each image using Microsoft Excel (version 16.100.1). Per condition (young, mid-age, old, HGPS, FUS-ALS, and C9orf72-ALS), ≥ 240 cells were analyzed using ≥3 independent cell lines with ≥4 seedings. Statistical analysis was performed using cell line and replicate means as independent data points. The used reagents and materials are listed in Suppl. Table 1.

### 2.8 Statistics

Statistical analyses were performed using GraphPad Prism 8 (version 8.2.1). After outlier removal across technical replicates (ROUT, Q=1%) and normality testing (D’Agostino-Pearson omnibus test and Shapiro-Wilk test), N/C ratios and CTCF values were averaged per biological replicate. Multi-group comparisons used Kruskal-Wallis test with Dunn’s post hoc test (non-normal distributed data) or one-way ANOVA with Tukey’s post-hoc test (normal distributed data). Significance levels: *p < 0.05, **p < 0.01, and ***p < 0.001. Data are shown as mean ± SEM.

## 3 Results

### 3.1 Characterization of cytoplasmic and nuclear protein fractions during aging

Nucleocytoplasmic shuttling is essential for proper cellular function, which gets disturbed in aging and age-related neurodegenerative processes. To systematically study changes in nucleocytoplasmic shuttling during aging, we performed an unbiased proteomic approach. For this we analyzed cytoplasmic and nuclear protein fractions from primary human fibroblasts derived from nine apparently healthy donors representing three age ranges across the human lifespan (3 month – 92 years) using shot-gun proteomics (Fig. 1A). Three individuals per age group [young (3 month-2years), mid-age (28-36 years), and old (75-92 years)], including both male and female donors, were examined (Table 1). Cell lines were previously characterized extensively including expression of classical age marks [19]. For each cell line, we performed nuclear and cytoplasmic protein fractionation, followed by mass spectrometry (MS) analysis (Fig. 1A). Principal component (PC) analysis revealed a clear separation between nuclear and cytoplasmic fractions, independent of donor age, confirming the robustness of the subcellular fractionation (Fig. 1B).

**Figure 1:**
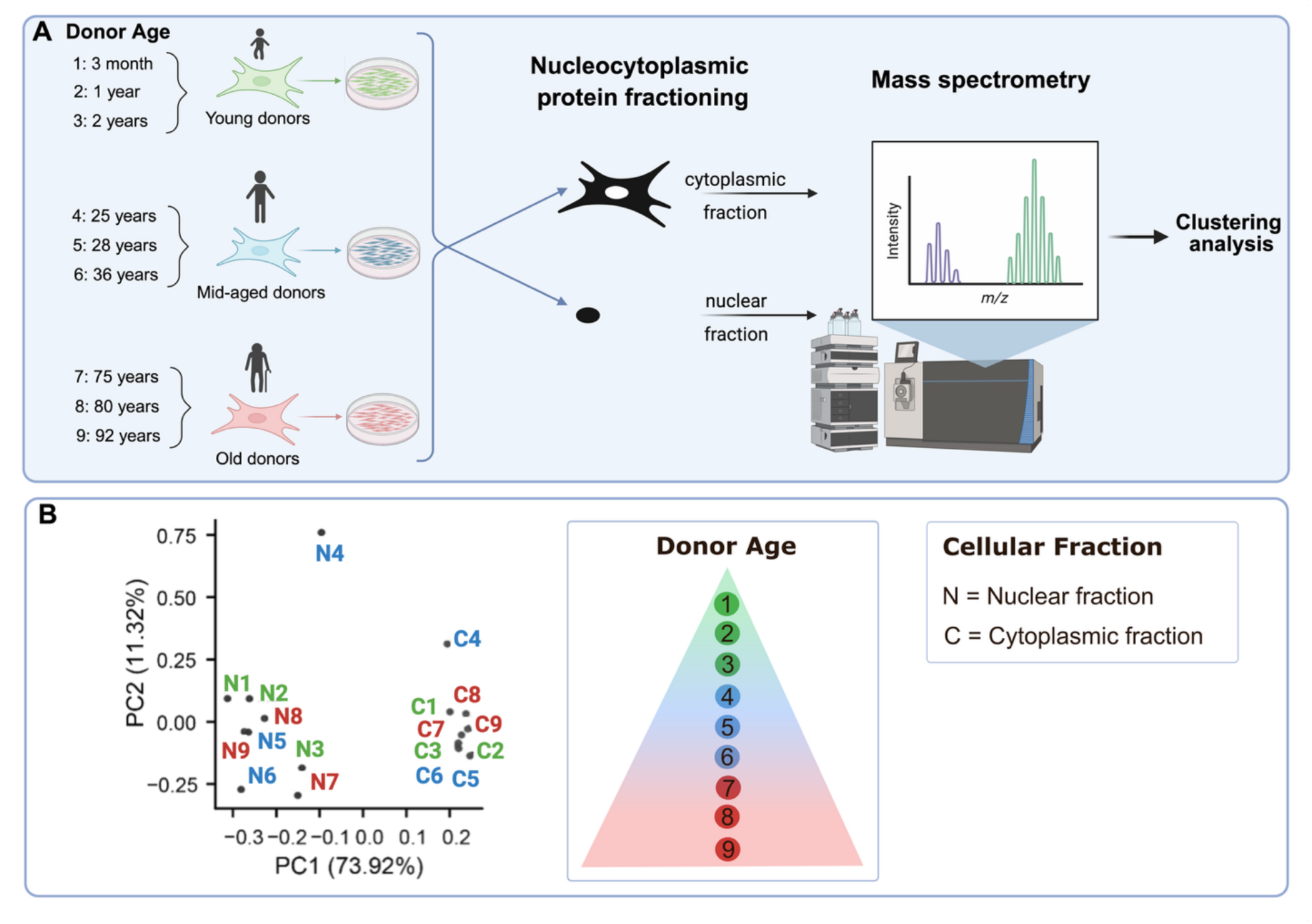
Proteomic analysis of age-dependent changes in nuclear and cytoplasmic protein distribution in human fibroblasts. **(A)** Experimental workflow. Cytoplasmic and nuclear fractions were prepared from dermal fibroblasts from young (3 months–2 years), mid-aged (25–36 years), and old (75–92 years) donors (n = 3 per group), followed by mass spectrometry and clustering analysis. **(B)** Principal component analysis (PCA) shows clear separation between nuclear (N) and cytoplasmic (C) fractions, independent of donor age. Colors indicate age groups (green = young, blue = mid-aged, red = old). The age pyramid illustrates the donor age distribution.

To validate the efficiency of subcellular fractionation, Gene ontology (GO)-based analysis was performed on proteins assigned to the cytoplasmic and nuclear fractions (Suppl. Fig. 1). Cytoplasmic fractions showed consistent enrichment for cytosolic proteins across all samples (GO: cytosol; Suppl. Fig. 1A). In contrast, nuclear fractions exhibit weaker enrichment of nucleoplasmic proteins (GO: nucleoplasm; Suppl. Fig. 1B). Using histone proteins as stringent nuclear markers, a clear nuclear enrichment was confirmed (Suppl. Fig. 1C). Enrichment patterns were consistent across all individuals, indicating reproducible fractionation quality. However, mid-age cell line 1 (Donor 5/ C4/N4) was excluded from proteomic analysis as an outlier due to aberrant enrichment patterns (Table 1, Suppl. Fig. 1). Our fibroblast lines from different donor age faithfully recapitulates fraction-specific protein profiles, enabling detailed investigation of aging effects on nuclear and cytoplasmic protein distribution.

### 3.2 Clustering analysis reveals distinct age-dependent protein pattern

To investigate protein clustering patterns associated with cellular aging and to characterize changes in nuclear and cytoplasmic protein distribution across aging, we applied fuzzy c-means clustering to time-course proteomic data. This analysis identified four distinct clusters in both cytoplasmic and nuclear fractions, using a membership cutoff of 0.7 (Fig. 2, Fig. 3). To functionally characterize these clusters, we performed GO enrichment analysis using enrichR against the GO Biological Process 2025 database (FDR < 0.05) (Fig. 2B, Fig. 3B), applying a custom background of all identified proteins from the MS dataset (see Methods section). Normalized protein abundance values and cluster-specific protein lists with GO Biological Process enrichment results are provided in supplementary Table 3.

**Figure 2:**
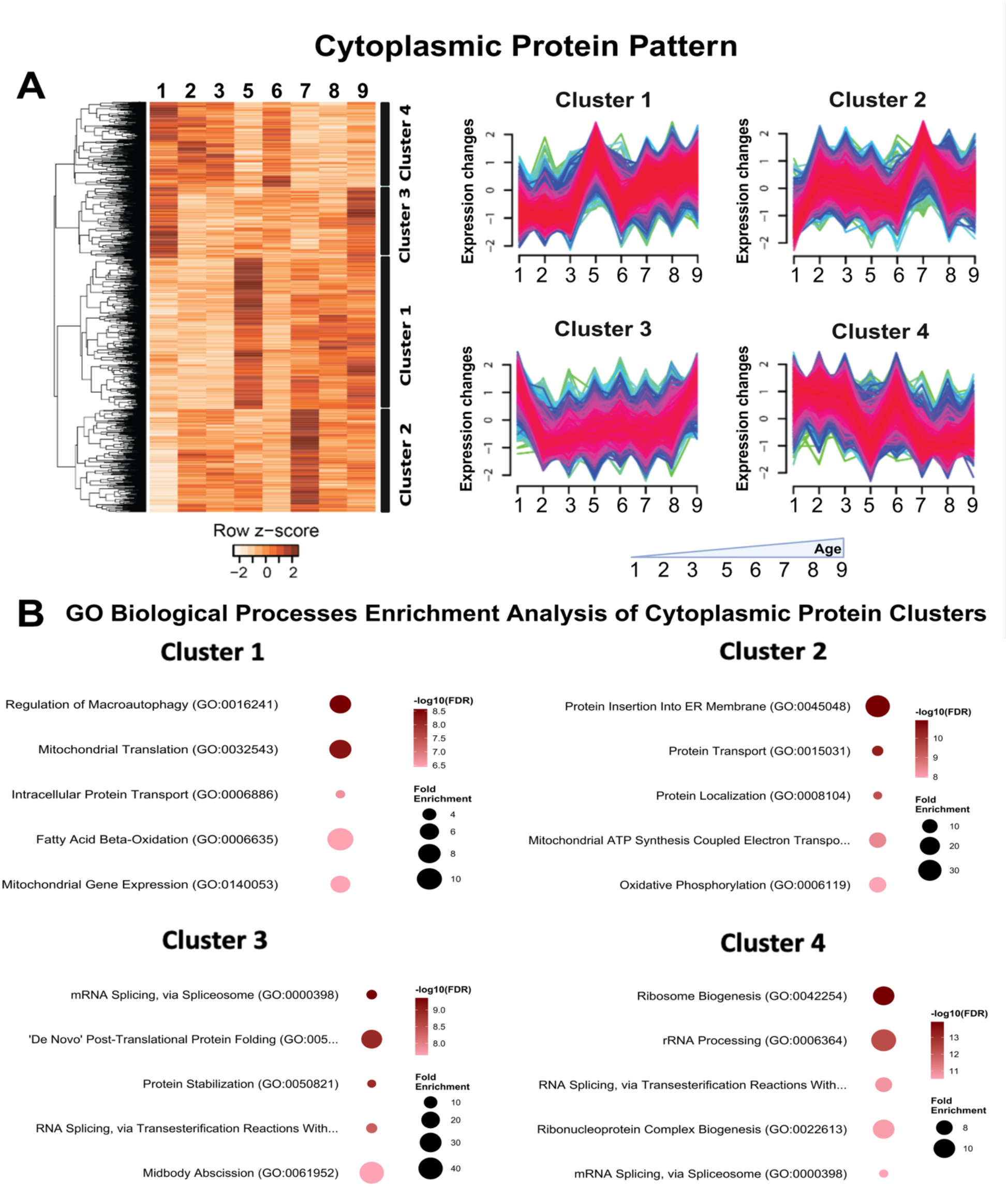
Age-associated clustering identifies trajectories of cytoplasmic proteins in human fibroblasts. **(A)** Heatmap of cytoplasmic protein expression (row z-scores) in fibroblast spanning 3 months to 92 years. Fuzzy c-means clustering identified four distinct clusters with age-related patterns (line plots, right). **(B)** GO enrichment analysis of biological processes per cytoplasmic cluster. Dot size indicates fold enrichment; color represents FDR. Cluster 1 (increase with age) is enriched for metabolic processes. Cluster 4 (decrease with age) is associated with ribosomal biogenesis. Clusters 2 and 3 (complex trajectories) are enriched for intracellular transport, RNA processing, and translation.

**Figure 3:**
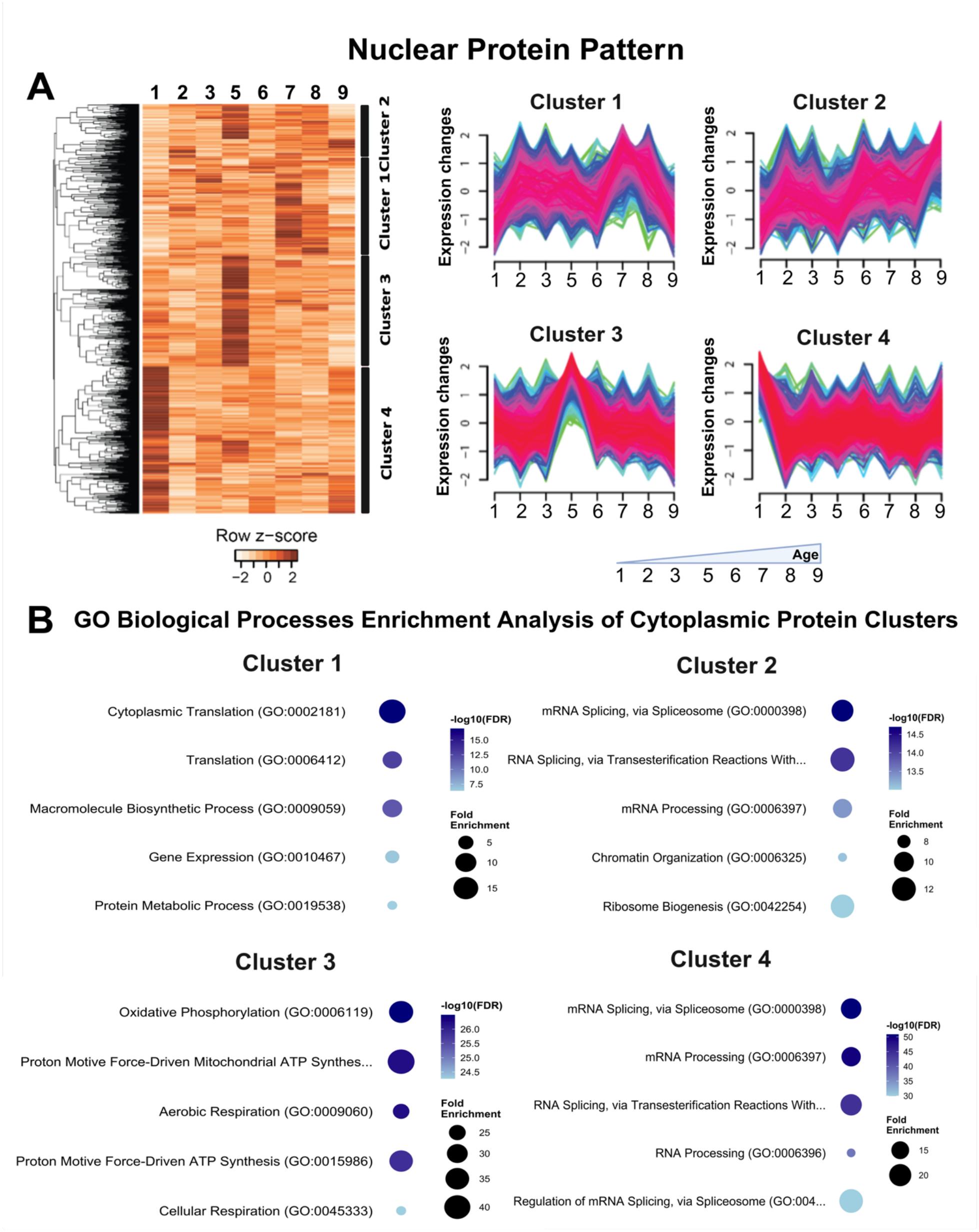
Age-associated clustering of nuclear proteomes reveals functional reorganization of RNA and chromatin-related processes. **(A)** Heatmap of nuclear protein expression (row z-scores) in fibroblasts spanning 3 months to 92 years. Fuzzy c-means clustering identified four distinct nuclear clusters with age-related abundance patterns (line plots, right). **(B)** GO enrichment analysis of biological processes per cluster. Dot size indicates fold enrichment; color represents the FDR. Cluster 2 proteins (increasing with age) are enriched for RNA splicing and chromatin organization. Cluster 4 (age-related decline, then stabilizing), are enriched for RNA processing and splicing. Clusters 1 and 3 (non-linear) are linked to mitochondrial metabolism and translation.

The heatmap of cytoplasmic protein fractions (Fig. 2A) displays four distinct expression trajectories. Proteins increasing in the cytosol during aging (cytoplasmic Cluster 1) are functionally associated with mitochondrial metabolism, autophagy, and intracellular transport. Notably, this cluster includes also NCT components such as the nucleoporin (Nup) Nup88 and several transport receptors (TNPO2, TNPO3, KPNA1, XPO7), indicating age-related cytoplasmic mislocalization of nuclear transport machinery as reported in neurodegenerative diseases [26]. Similarly, cytoplasmic Cluster 2 proteins increase with age but exhibit a plateau in older fibroblasts rather than continuous elevation. This cluster is enriched for protein insertion into the ER membrane, protein trafficking and localization, alongside mitochondrial bioenergetics (Fig. 2B). Cytoplasmic Cluster 3 displays a U-shaped trajectory, with proteins declining initially before increasing in older age (Fig. 2A). This cluster combines mRNA splicing with protein folding and stabilization (Fig. 2B), indicating dynamic regulation of RNA processing and protein quality control during aging. Cytoplasmic Cluster 4 contains proteins that decreased with age and is enriched for ribosome biogenesis and rRNA processing (Fig. 2B), pointing towards a reduced protein synthesis capacity which is an established hallmark of aging [27]. Interestingly, individual components of the nuclear pore complex, such as Nup98 and Nup50, were also found in this cluster.

A similar clustering approach applied to the proteome of nuclear fractions revealed four distinct nuclear clusters with age-associated expression patterns, too (Fig. 3A). Nuclear Cluster 1 displays a stable expression after an initial increase throughout cellular aging and is strikingly enriched for cytoplasmic translation (GO:0002181), alongside macromolecule biosynthesis and general translation processes (Fig. 3B), revealing age-associated nuclear accumulation of translation components that normally function in the cytoplasm. In contrast, nuclear Cluster 4 comprises proteins that show reduced nuclear abundance with a decline particularly evident in early aging samples followed by a stable expression and was strongly enriched for mRNA splicing and processing machinery (72/211 and 73/226 proteins, respectively; Fig. 3B; Suppl. Table 3). Nuclear Cluster 2 includes proteins with increasing abundance during aging and was enriched for chromatin organization and RNA splicing with substantially fewer splicing-related proteins compared to Cluster 4 (28/211 and 27/226 proteins; Fig. 3B; Suppl. Table 3). Cluster 3 displays relatively stable expression across aging except for sample 5 (N5) and is enriched for oxidative phosphorylation and mitochondrial ATP synthesis machinery (Fig. 3B), representing nuclear-encoded mitochondrial respiratory chain components.

Together, the nuclear accumulation of cytoplasmic translation machinery (nuclear Cluster 1) and cytoplasmic decline of ribosome biogenesis (cytoplasmic Cluster 4) suggest age-associated progressive impairment of the translation apparatus, while nuclear depletion of mRNA processing machinery (nuclear Cluster 4) points to a broader deterioration of gene expression from protein synthesis. These findings reveal that cellular aging involves not only compartment-specific changes but particularly a progressive disturbance of proper protein localization across the nucleocytoplasmic boundary, which particularly involves Nup50, Nup98 and Nup88 themselves as well as transport factors.

### 3.3 Protein redistribution during aging links RNA metabolism and nucleocytoplasmic transport to neurodegenerative signatures

The nucleocytoplasmic localization of a protein is determined by three factors: the protein itself, mainly through its targeting signals (NLS and NES), the NCT machinery, and the integrity of the nuclear envelope and nuclear shape. Each of these is vulnerable during aging, and the NPC in particular is inherently long-lived and deteriorates with age [28].

Building on the observed general alterations in NCT components (Fig. 2) and nuclear and cytoplasmic protein clusters (Fig. 2, 3) in aging cells, we further investigated which specific proteins undergo age-related shifts in subcellular localization. Therefore, we analyzed the intersection of proteins exhibiting inverse abundance in cytoplasmic and nuclear fractions. Proteins that decreased in nuclear abundance (nuclear Cluster 4) and simultaneously increased in the cytoplasm (cytoplasmic Clusters 1 and 2) were classified as undergoing nuclear to cytoplasmic redistribution (Suppl. Table 3,4 and suppl. Fig. 2A, C, E, G). Conversely, proteins with reduced cytoplasmic levels (cytoplasmic Cluster 4) and elevated nuclear abundance (nuclear Cluster 2) were considered to exhibit cytoplasmic to nuclear translocation (Suppl. Table 3,4 and suppl. Fig. 2B, D, F, H). We identified 151 proteins with altered subcellular localization during cellular aging. Of note, the largest fraction represented RBPs, defined by the GO term RNA binding (GO:0003723; 67 of 151). Among these RBPs, 41 relocated to the cytoplasm and 26 to the nucleus, demonstrating a significant enrichment of RBPs among proteins with altered subcellular distribution during aging (Fig. 4A). This pronounced representation of RBPs (44% of mislocalized proteins) is consistent with their dependence on active NCT for proper localization and their vulnerability to compartmentalization defects in aging and neurodegeneration [29,30]. To gain functional insights into proteins undergoing age-related subcellular redistribution, we performed gene set enrichment analysis using the enrichR package in R. Proteins showing nucleus to cytoplasm or cytoplasm to nucleus translocation were separately analyzed against multiple databases including GO Biological Process, Cellular Component and Molecular Function 2025, KEGG 2021 Human, and Reactome Pathways 2024. Significantly enriched terms were identified using an adjusted p-value (FDR) cutoff of < 0.05. Representative terms are summarized in Fig. 4A, and a comprehensive overview the enrichment results is provided in Suppl. Fig. 2 and Suppl. Table 4.

**Figure 4:**
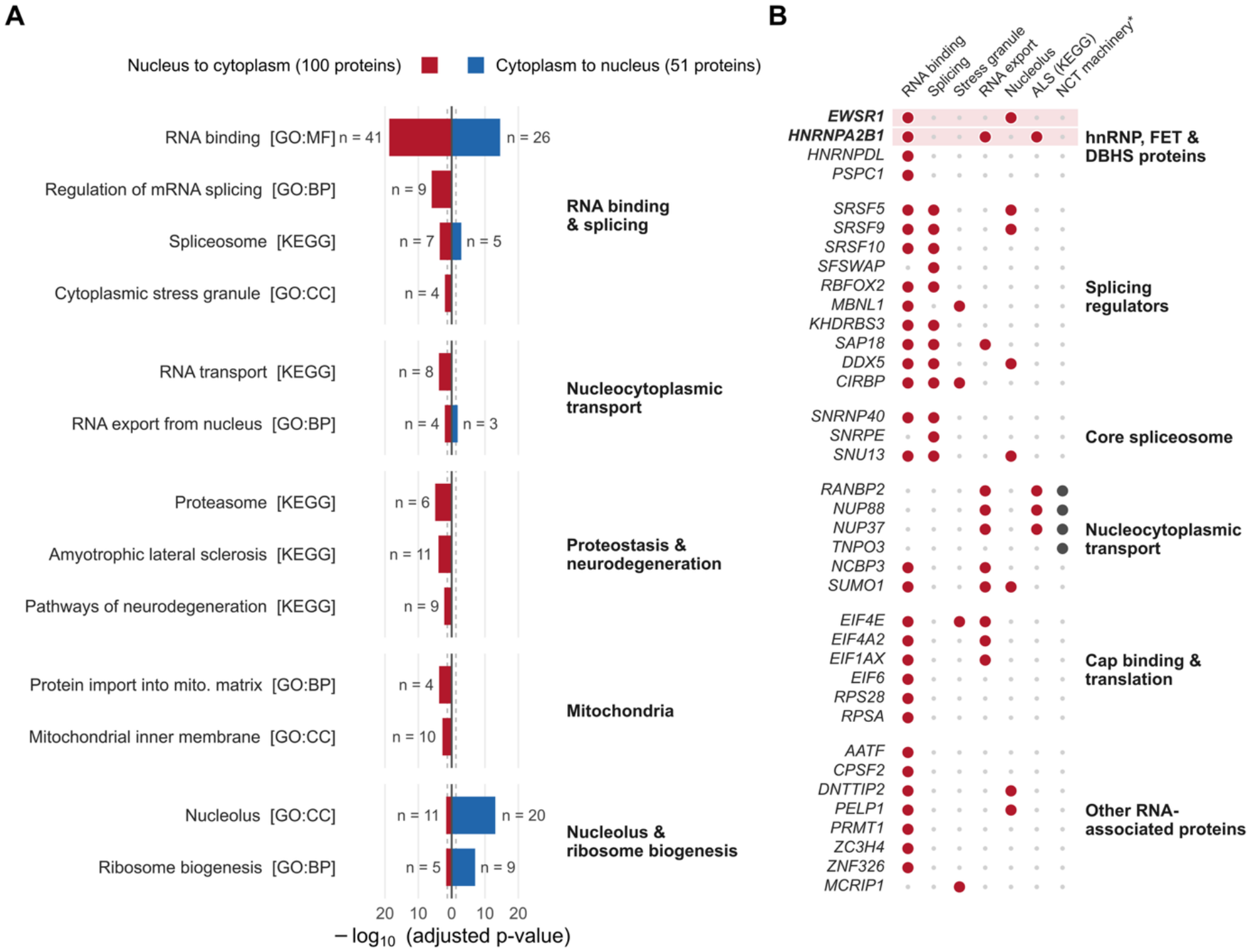
Aging induces nucleocytoplasmic redistribution of RNA-binding proteins, with nuclear loss of slicing regulators and nucleocytoplasmic transport components. (A) Selected Gene Ontology (GO), KEGG, and Reactome enrichment terms of proteins shifting localization during aging, grouped by functional theme; the source database is given in brackets. Nucleus to cytoplasm redistributed proteins (red) are enriched for RNA binding, splicing regulation, stress granules, RNA transport, the proteasome, neurodegeneration pathways including ALS, and mitochondrial protein import. Cytoplasm to nucleus redistributed proteins (blue) are enriched for RNA binding, the spliceosome, the nucleolus, and ribosome biogenesis. Bar length represents −log₁₀ (adjusted p-value); n, number of proteins per term; dashed lines, FDR = 0.05. (B) RNA-binding and nucleocytoplasmic transport proteins redistributing from the nucleus to the cytoplasm during aging, grouped by functional class (UniProt). Circles indicate membership in the respective enrichment term. *Nucleoporins and nuclear transport receptors according to UniProt annotation, not derived from enrichment analysis (grey circles).

Proteins redistributed to the cytoplasm during aging were dominated by RBPs, with RNA-binding as the most significantly enriched term (41 of 100 proteins, Fig. 4A). In addition, these proteins were enriched for regulation of mRNA splicing, the spliceosome, cytoplasmic stress granules, and RNA transport (Fig. 4A; Suppl. Fig. 2A, C, E, G). The proteins underlying these terms comprised the SR proteins SRSF5, SRSF9 and SRSF10, further splicing regulators such as RBFOX2, MBNL1 and KHDRBS3, components of the core spliceosome, and the hnRNP and FET family members hnRNPA2B1 and EWSR1 (Fig. 4B). Notably, components of the NCT machinery and of the nuclear envelope itself were among the cytoplasmically redistributed proteins as well, including the nucleoporins RANBP2, NUP88 and NUP37, the LINC complex component SYNE2, and TNPO3, the nuclear import receptor for SR proteins (Fig. 4B). The concomitant cytoplasmic shift of TNPO3 and several of its SR protein cargoes is consistent with an age-related impairment of SR protein nuclear import. KEGG pathway analysis further revealed enrichment of the proteasome and of neurodegenerative disease pathways, with ALS as the most significantly enriched disease pathway, followed by spinocerebellar ataxia, Alzheimer’s, Huntington’s and Parkinson’s disease (Fig. 4A; Suppl. Fig. 2E). Besides proteasome subunits, the ALS pathway comprised the nucleoporins RANBP2, NUP88 and NUP37 as well as hnRNPA2B1 (Fig. 4B), thereby linking the cytoplasmic redistribution of NCT components and RBPs to ALS-related pathomechanisms. Terms related to mitochondrial protein import were also enriched (Fig. 4A; Suppl. Fig. 2A, C).

Proteins that underwent nuclear relocalization during cellular aging were likewise enriched for RNA binding (26 of 51 proteins), but showed a distinct functional profile dominated by the nucleolus and ribosome biogenesis (Fig. 4A; Suppl. Fig. 2B, D). Further enriched terms related to the spliceosome, mRNA splicing, and RNA export from the nucleus (Fig. 4A; Suppl. Fig. 2D, F, H). In contrast to the reverse direction, KEGG pathway analysis showed no enrichment in neurodegenerative disease pathways (Suppl. Fig. 2F).

To test whether the redistributed proteins are themselves substrates of the transport machinery, we annotated all 151 redistributed proteins for their nucleocytoplasmic transport route (Suppl. Table 5). Of these, 46 were resident in other compartments, mainly mitochondria, Golgi apparatus and endoplasmic reticulum, and 7 were components of the NPC, the nuclear envelope or transport receptors themselves, leaving 98 candidate cargo proteins, 57 with nuclear to cytoplasmic and 41 with cytoplasmic to nuclear redistribution (Suppl. Fig. 3). Among them, 27 had a defined receptor route and 22 translocate as subunits of assembled complexes, while 3 fall within the passive diffusion mass range, 40 were screen hits without an assignable route and 6 remained unknown (Suppl. Fig. 3A). The defined routes comprised Transportin-1/-2 (13 proteins), Transportin-3 (6), Importin-α/β1 (6), Importin-β1 alone (4), Importin-13 (3), and Importin-9 and Importin-8 (1 each), counted once per annotated receptor, with no pathway showing a directional preference (Suppl. Fig. 3B). The large unassigned fraction reflects the current state of published cargo annotation rather than a property of our dataset.

Together, these results suggest that aging is associated with widespread changes in the abundance of nuclear and cytoplasmic proteins, with the bidirectional redistribution of RBPs of distinct functional signatures being of the utmost significance: splicing regulators, hnRNP and FET proteins, and components of the NCT machinery shift to the cytoplasm, whereas nucleolar and ribosome biogenesis factors accumulate in the nucleus. The redistributed cargo spans all major import routes without a preference for a single receptor pathway, indicating that the age-associated shift is not confined to one class of transport substrate. The cytoplasmic redistribution of nucleoporins and nuclear import receptors together with ALS-associated RBPs such as hnRNPA2B1 and the FUS-related FET protein EWSR1 suggests that age-related NCT impairment creates molecular conditions also found in neurodegeneration and might thus contribute to the increased vulnerability to neurodegeneration during aging.

### 3.4 Aberrant subcellular localization of ALS-linked RBPs in physiological aging and in genetically defined models of NCT disruption

Age-related stressors aggravate NCT dysfunction, causing nuclear proteins like RBPs to mislocalize to the cytoplasm [29,31]. To validate the proteomic data and particularly the evidence of RBP mislocalization, as most prominent protein family mislocalized, we performed immunofluorescence staining (IF) across aging (young, mid-age, old fibroblasts) for selected ALS-associated proteins (heterogeneous nuclear ribonucleoprotein A2/B1 [hnRNPA2B1] and EWS RNA Binding Protein 1 [EWSR1]) that were identified in our proteomics dataset and exhibited a cytoplasmic shift during cellular aging. Additional ALS-related RBPs (Splicing factor proline- and glutamine-rich [SFPQ], Fused in sarcoma [FUS], TAR DNA-binding protein 43 [TDP-43], TATA-binding protein Associated Factor 15 [TAF15] and TIA1 Cytotoxic Granule Associated RNA Binding Protein Like 1 [TIAR]) were included due to the very prominent enrichment of the KEGG pathway for ALS among cytoplasmically mislocalized proteins (Fig. 4A; Suppl. Fig. 2E). To dissect whether this redistribution also occurs when nucleocytoplasmic localization is disturbed at a defined level, we extended this analysis to fibroblasts from patients with HGPS, FUS-ALS and C9orf72-ALS, in which the nuclear lamina, the targeting signal of the cargo, and the NPC are primarily affected.

First, we were able to validate the cytoplasmic shift of hnRNPA2B1 and EWSR1 which exhibited a decreased N/C ratio during cellular aging (Fig. 5A, B). Additional ALS-related RBPs including FUS, TDP-43 and SFPQ similarly showed progressive nuclear to cytoplasmic mislocalization during aging, with FUS displaying the most pronounced shift (Fig. 5C, D, E). In contrast, TIAR and TAF15 remained predominantly nuclear across all age groups (Suppl. Fig. 4), suggesting differential sensitivity of individual RBPs to age-related NCT dysfunction rather than a uniform collapse of nuclear retention.

**Figure 5:**
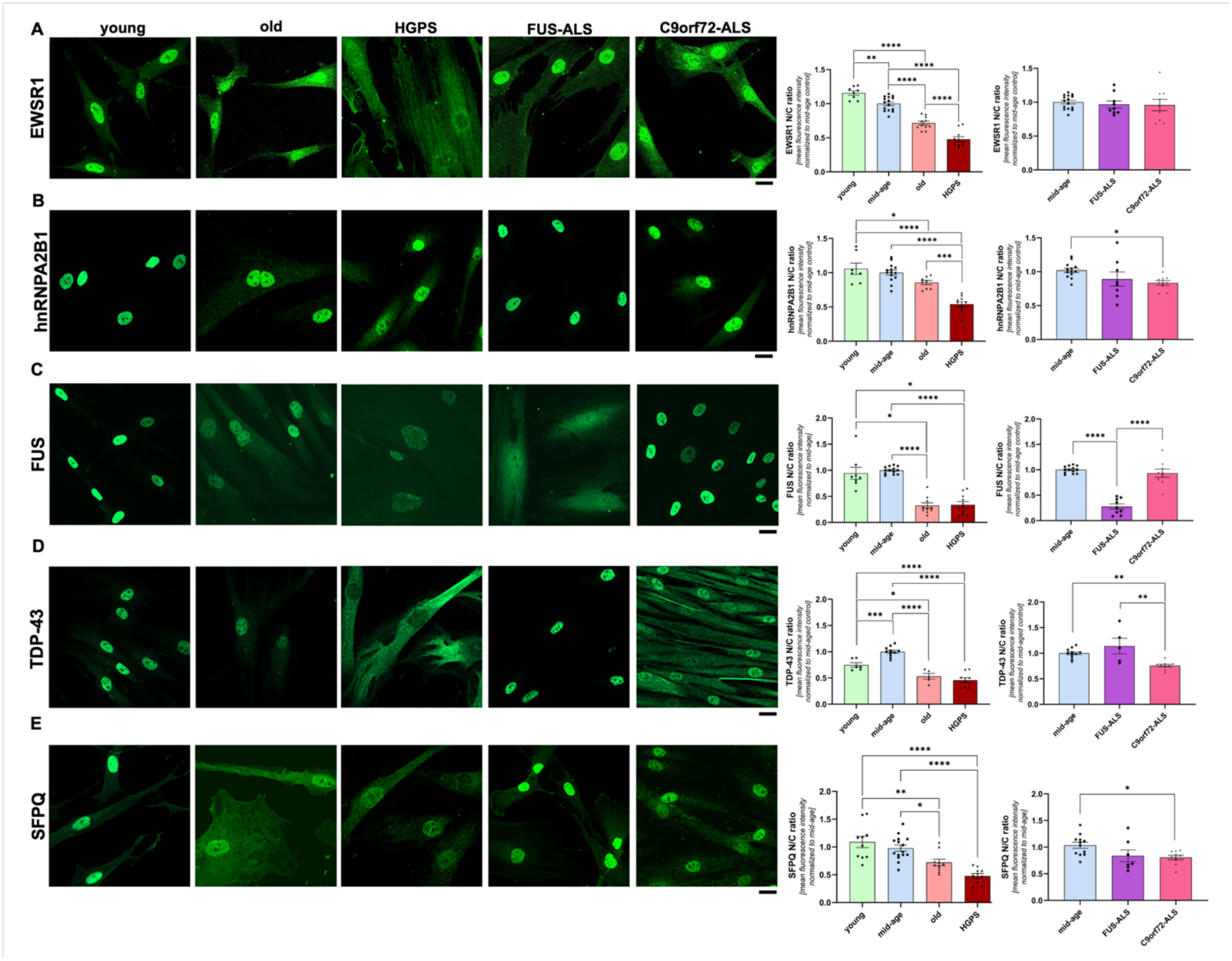
Cytoplasmic mislocalization of ALS-related RNA-binding proteins in aged, HGPS, and ALS fibroblasts. (A–E) Representative immunofluorescence images (left) and quantification of nuclear-to-cytoplasmic (N/C) ratios (right) for EWSR1 (A), hnRNPA2B1 (B), FUS (C), TDP-43 (D), and SFPQ (E) in young, mid-age, old, HGPS, FUS-ALS, and C9orf72-ALS fibroblasts. Scale bar = 20 μm. All RBPs showed progressively reduced N/C ratios during physiological aging and in HGPS fibroblasts. In FUS-ALS, only FUS was redistributed to the cytoplasm, whereas C9orf72-ALS fibroblasts exhibited reduced N/C ratios for hnRNPA2B1, TDP-43, and SFPQ with unaltered FUS localization. Data are normalized to mid-age controls and presented as mean ± SEM. Normal distribution was assessed using the Shapiro-Wilk test. Statistical significance was determined using one-way ANOVA with Tukey’s post hoc test for normally distributed data and Kruskal-Wallis test with Dunn’s post hoc test otherwise; *p < 0.05, **p < 0.01, ***p < 0.001, ****p < 0.0001.

Next, we investigated a monogenetic disease causing severe disturbance of the nuclear envelope, the premature aging syndrome HGPS, in which progerin disrupts the nuclear lamina. HGPS fibroblasts recapitulated this pattern: observed during physiological aging all five RBPs mislocalized during physiological aging showed a reduced N/C ratio compared to age-matched young controls (Fig. 5A–E). For hnRNPA2B1 and EWSR1, this reduction was significantly stronger than in aged fibroblasts, whereas the remaining RBPs were affected to a comparable extent in both conditions. In addition, TAF15 and TIAR, which were unaffected by physiological aging, were markedly redistributed to the cytoplasm in HGPS cells (Suppl. Fig. 4), indicating that a primary defect of the nuclear envelope affects a broader spectrum of RBPs than chronological aging alone.

Next, we investigated a condition in which the cargo itself is primarily affected, in the context of ALS - the most significantly enriched disease pathway in the KEGG pathway analysis above. Given that FUS showed a most prominent cytoplasmic mislocalization in physiological cellular aging, we further analyzed fibroblasts from FUS-ALS patients. FUS-ALS is a monogenic form of ALS in which the hotspot for disease-causing mutations lies within the NLS region [32], causing a cytoplasmic mislocalization of the RBP FUS [33]. As expected, prominent nuclear depletion and cytoplasmic shift of FUS was found, consistent with its mutation-driven import defect (Fig. 5C). All other RBPs analyzed, remained unchanged compared to mid-age controls (Fig. 5; Suppl. Fig. 3), deviated from the aging-associated pattern and indicating a selective, mutation-driven redistribution rather than a generalized one.

Finally, we analyzed an age-related disease in which the NPC itself is compromised. C9orf72-ALS fibroblasts displayed the opposite constellation. FUS and EWSR1 localization was unaffected, whereas hnRNPA2B1, TDP-43 and SFPQ (Fig. 5B, D, E) as well as TAF15 and TIAR (Suppl. Fig. 4) showed significantly reduced N/C ratios compared to mid-age controls. This broader redistribution is in line with the direct interference of repeat RNA and dipeptide repeat proteins with the transport machinery [9,10] and resembles the pattern observed during physiological aging more closely than the selective defect seen in FUS-ALS.

Having shown age-related changes of the translation apparatus with the nuclear accumulation of cytoplasmic translation machinery and cytoplasmic decline of ribosome biogenesis factors, we finally assessed total protein expression of the selected RBPs. Quantification of total protein expression (CTCF, Suppl. Fig. 5) revealed an additional age-dependent dimension: hnRNPA2B1, FUS, TDP-43 and SFPQ were significantly reduced in old fibroblasts. Primary nuclear envelope pathology led to reduced expression of FUS, SFPQ and TIAR in HGPS cells, indicating that physiological and accelerated aging compromise not only the nuclear retention but also the overall availability of RBPs. In contrast, neither NLS disturbance (FUS-ALS) nor disturbed NPC (C9orf72-ALS) was associated with changes in total protein levels of the respective RBPs compared with young, mid-age and old controls, demonstrating that the altered N/C ratios reflect subcellular redistribution rather than changes in protein levels.

Together, these findings reveal aberrant cytoplasmic mislocalization of RBPs in physiological aging as well as in premature aging diseases and in both genetic forms of ALS, with distinct protein-specific signatures depending on the mode of NCT disturbance: a selective defect in FUS-ALS versus broad RBP mislocalization in aging, HGPS and C9orf72-ALS.

### 3.5 Functional decline of nucleocytoplasmic transport during aging, HGPS and ALS

Having observed distinct pattern of RBP mislocalization among aging, premature aging and FUS- as well as C9orf72-ALS yet finding association with NCT components including nucleoporins and transport factors, we aimed to address whether a general impairment of NCT underlies these conditions. For this we employed a dual reporter system expressing tdTomato containing both a nuclear export sequence (NES) and a nuclear localization sequence (NLS) [10]. Carrying a classical NLS and a leucine-rich NES, it shuttles continuously via importin-α/β1 and exportin-1, so that its nuclear to cytoplasmic (N/C) fluorescence ratio reflects transport capacity, with a high N/C ratio indicating intact NCT. This reporter enables quantitative assessment of NCT dynamics by measuring the nuclear to cytoplasmic (N/C) fluorescence ratio, showing nuclear predominance with a high N/C ratio in cells with proper NCT function. For assay validation, treatment of young healthy donor fibroblasts with either the nuclear import inhibitor Importazole (10 µM for 3 h) or the nuclear export inhibitor Leptomycin B (20 nM for 3 h) confirmed the assay’s sensitivity and specificity. Importazole treatment resulted in a visible cytoplasmic redistribution of tdTomato, leading to a significant reduction in the N/C ratio and confirming an effective nuclear import inhibition. Conversely, Leptomycin B treatment led to a pronounced and highly significant increase of the tdTomato N/C ratio, demonstrating a nuclear export inhibition (Suppl. Fig. 6).

We applied this reporter to fibroblasts derived from donors of different age groups (young, mid-aged, old) as well as from patients with HGPS. In fibroblasts from aged donors, we observed a marked reduction in nuclear reporter signal and a corresponding increase in cytoplasmic localization, reflected by significantly lower N/C fluorescence ratios compared to young donors (Fig. 6A). Mid-age cells exhibited intermediate values, consistent with a progressive decline in NCT efficiency during aging. Strikingly, HGPS fibroblasts showed a reduction of comparable magnitude: the N/C ratios were significantly lower than those of age-matched young and of mid-age donors and did not differ significantly from old donors (Fig. 6A), although the HGPS donors were of young chronological age.

**Figure 6:**
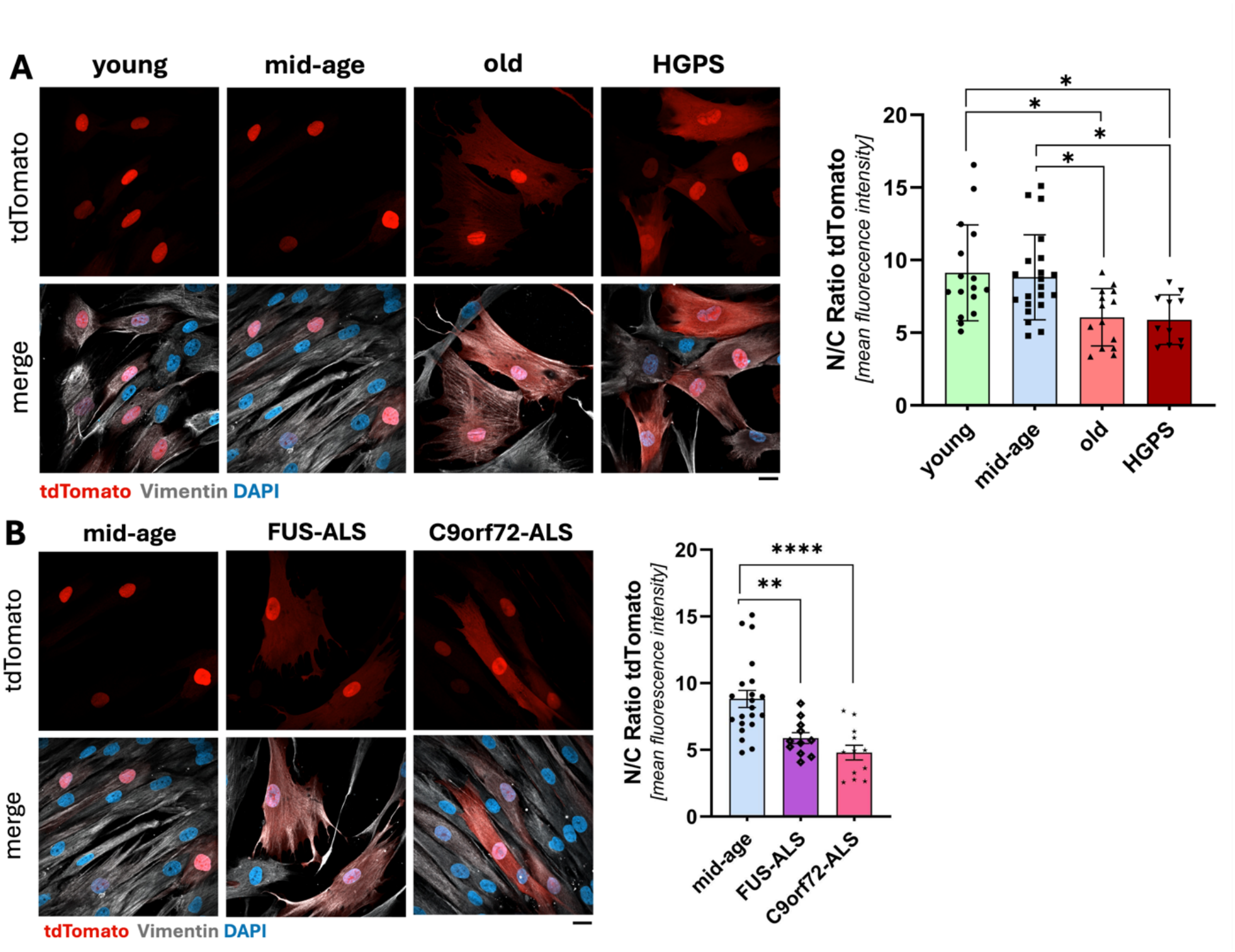
Functional decline of nucleocytoplasmic transport in physiological, HGPS and in ALS fibroblasts. **(A)** Representative images of the tdTomato NCT reporter (NLS-tdTomato-NES) in fibroblasts from young, mid-aged and old donors and from HGPS patients, with quantification of the nuclear to cytoplasmic (N/C) ratio. Old and HGPS fibroblasts show increased cytoplasmic signal and significantly reduced N/C ratios, indicating impaired NCT. **(B)** Representative images and N/C ratio quantification of the tdTomato reporter in fibroblasts from FUS-ALS and C9orf72-ALS patients compared to age-matched mid-aged controls. Both ALS groups show a pronounced cytoplasmic redistribution of the reporter with significantly reduced N/C ratios. All data are presented as mean ± SEM; statistical significance was determined using the Kruskal–Wallis test with Dunn’s post hoc test; *p < 0.05, **p < 0.01, ****p < 0.0001. Scale bar = 20 μm.

C9orf72-ALS patient fibroblasts, in which the NPC itself is affected, likewise exhibited a pronounced cytoplasmic redistribution of the reporter, with significantly reduced N/C ratios compared with age-matched mid-age controls (Fig. 6B). Notably, FUS-ALS patient fibroblasts, in which only the mutated RBP itself was mislocalized, showed the same picture: their reporter N/C ratios were comparable to those of aged donors and significantly lower than age-matched mid-aged controls (Fig. 6B). Thus, FUS-ALS fibroblasts show a broader disturbance of NCT than of FUS alone, extending the altered nuclear pore composition and reduced import capacity reported in FUS-ALS models [7] to patient fibroblasts.

These data provide direct functional evidence that NCT becomes progressively impaired during physiological aging, is equally affected in HGPS, and is likewise compromised in both FUS- and C9orf72-ALS despite distinct patterns of individual RBP mislocalization. This decline likely contributes to the disrupted subcellular compartmentalization of regulatory proteins, particularly RBPs, as observed in our analyses. Together, these findings identify NCT impairment as a shared feature of physiological aging, HGPS and ALS and establish defective NCT as a mechanistic link between aging and neurodegeneration.

## 4 Discussion

Disruption of NCT is prevalent in physiological aging and has been implicated in various neurodegenerative disease including ALS [28,30,34–36]. NCT is essential for maintaining subcellular compartmentalization of regulatory macromolecules, including RBPs, which orchestrate RNA processing, localization and decay. Perturbations in this system can lead to cytoplasmic mislocalization and aggregation of RBPs, thereby impairing splicing and translation while promoting stress granule persistence, changes that compromise neuronal function and increase vulnerability [18,37,38]. However, the mechanistic connections between age-related NCT decline and neurodegeneration remain incompletely understood, particularly regarding RNA metabolism, which critically depends on proper nuclear and cytoplasmic compartmentalization.

In this study, we provide comprehensive proteomic, cellular, and functional evidence that physiological aging, HGPS, and both FUS- and C9orf72-ALS display progressive impairment of NCT. These conditions compromise nucleocytoplasmic localization at different levels: the targeting signal of the cargo in FUS-ALS, the NPC in C9orf72-ALS, and the nuclear lamina in HGPS. While all contexts show a general decline in NCT integrity, the pattern of RBP mislocalization differs: FUS-ALS exhibits cytoplasmic accumulation predominantly of FUS, whereas aging, HGPS and C9orf72-ALS are associated with a broader redistribution of multiple RBPs. Quantitative proteomic analysis of nuclear and cytoplasmic fractions derived from fibroblasts during biological aging revealed age-associated proteomic shifts characterized by nuclear depletion and cytoplasmic enrichment of key regulatory proteins, including multiple RBPs. Pathway enrichment analyses linked these redistributed proteins to RNA metabolism, protein degradation, and stress granule formation, molecular pathways known to be disrupted in ALS and other neurodegenerative conditions [7,18,33,38–40]. These proteomic signatures indicate a progressive decline in nuclear to cytoplasmic transport function converging on a shared phenotype of disrupted RNA metabolism.

The age-associated decline of cytoplasmic ribosomal proteins (cytoplasmic Cluster 4) is consistent with reduced protein synthesis capacity, an established hallmark of aging [27], and fits the reduced total protein levels of several RBPs in aged and HGPS fibroblasts. Together, this underscores that our model system is suitable to study age-related dysfunction. To directly validate these proteomic observations, we conducted IF analyses and employed a fluorescent reporter assay to assess NCT function at the cellular level. Reporter localization confirmed a significant age-associated decline in nuclear import efficiency, with defects most pronounced in ALS fibroblasts, surprisingly. HGPS fibroblasts displayed a comparable reduction of reporter N/C ratios, indistinguishable from that of old donors. Thus, a primary defect of the nuclear envelope reduces general transport capacity to the same extent as chronological aging, although the pattern of RBP mislocalization in HGPS was broader. These results indicate that proteomic changes reflect functional impairments in the nuclear transport machinery, consistent with previous observations that aging impairs NPC composition and function [28], leading to reduced nuclear import and altered nuclear retention of key regulatory proteins.

Importantly, in both FUS- and C9orf72-ALS subtypes this impairment extends beyond defective shuttling of individual mutant RBPs. In FUS-ALS, FUS was the only mislocalized protein among the RBPs examined, yet the shuttle reporter, which enters the nucleus through the classical importin-α/β1 route, was impaired to the same extent as in aged fibroblasts. The affected routes therefore extend beyond the transportin-dependent import of the mutated protein itself. In C9orf72-ALS, where no RBP is mutated but NPC composition is altered, five of the seven RBPs examined were redistributed and the reporter was impaired to a similar degree, consistent with a lesion at the pore itself, which lies upstream of individual receptor pathways. A comparable breadth is evident in physiological aging, for which the proteomics provides the most detailed picture. Among the proteins redistributed during aging were the nucleoporins RANBP2, NUP88 and NUP37, the LINC complex component SYNE2, and TNPO3, the import receptor for SR proteins, which shifted together with its own RS domain cargoes SRSF5, SRSF9 and SRSF10 - a constellation in which a receptor and its substrates are affected together. Annotating the redistributed proteins to their transport routes identified cargo of all major import receptors, with no single pathway predominating among the assignable routes and no preference for one direction of redistribution. Together, these findings indicate that loss of compartmentalization in aging and ALS arises at several levels of the transport system rather than from failure of a single receptor pathway, and they provide the molecular context in which phase-separating proteins such as FUS or TDP-43 become more prone to pathogenic aggregation and stress granule persistence [13,41].

The pronounced cytoplasmic mislocalization of RBPs observed in aged cells implicates impaired nuclear import or retention as a primary defect. This is particularly relevant for RBPs that possess low-complexity domains and undergo phase separation, rendering them vulnerable to changes in compartmentalization and stress [41]. Although it remains debated whether protein redistribution in ALS reflects toxic cytoplasmic gain or rather nuclear loss of function [40,42,43], our findings of consistently reduced N/C RBP ratios suggest that persistent altered subcellular distribution may act as a molecular trigger for downstream dysfunction of general importance during aging.

The striking enrichment of neurodegenerative disease pathways, particularly ALS, among nucleus to cytoplasm redistributed proteins suggests that “default” age-related cytoplasmic mislocalization may contribute significantly to neurodegeneration risk. Of the 151 proteins showing altered subcellular distribution during aging, 67 (44%) were RBPs, with 41 relocalizing to the cytoplasm. Importantly, NCT dysfunction affected the RBPs examined heterogeneously, and which RBPs were affected depended on the level at which transport was compromised. NCT dysfunction affected the RBPs examined heterogeneously, and the resulting signatures map onto the level at which transport was compromised. A primary defect of the nuclear envelope (HGPS) produced the broadest phenotype, with all seven RBPs redistributed. A defect confined to the targeting signal of a single cargo (FUS-ALS) produced the narrowest, with FUS as the only mislocalized RBP. A lesion at the pore (C9orf72-ALS) produced a broad but distinct set, sparing FUS and EWSR1 while affecting TAF15 and TIAR, which remained nuclear in physiological aging and in FUS-ALS. The spectrum of affected RBPs therefore reports on the site of the lesion rather than on the severity of the transport defect alone, indicating differential rather than uniform vulnerability of RBPs to transport decline. The prominent enrichment of RBPs among redistributed proteins further points towards age-related dysregulation of RNA metabolism and nuclear to cytoplasmic compartmentalization. The observed cytoplasmic accumulation, accompanied by nuclear loss, suggests this redistribution is not merely passive but represents a pathological threshold beyond which post-transcriptional regulation becomes compromised. Such mislocalization is likely to disrupt essential RNA processes, including splicing regulation, RNA transport, and degradation, and may contribute to toxic protein aggregation [12,44]. Supporting this model, a recent study using directly programmed neurons in the context of aging reported similar RBP mislocalization accompanied by a broad depletion of splicing- and transport-related RBPs, despite stable transcript levels, linking these changes to widespread splicing alterations [45]. Consistently, our enrichment analyses identified splicing-related processes as prominently affected in aging, highlighting disrupted RNA metabolism as a common downstream consequence of age-induced RBP mislocalization. This is particularly relevant in neurodegenerative diseases such as ALS, where RBP mislocalization has been shown to impair RNA binding, especially to intronic regions and cryptic exon splice sites in disease-relevant genes like STMN2 and UNC13A [46–48]. Rhine et al. proposed TDP-43 mislocalization as an initiating event in age-related neurodegeneration [45]. We confirm age-associated TDP-43 redistribution in aged and HGPS fibroblasts, but observed it alongside EWSR1, hnRNPA2B1, FUS and SFPQ, suggesting a much broader loss of nuclear RBP retention rather than a TDP-43-specific event. In addition, aged fibroblasts showed not only a shift in TDP-43 localization but also reduced total TDP-43 levels, whereas abundance was unchanged in both ALS subtypes.

EWSR1 represents a noteworthy finding. This multifunctional RBP, which showed validated cytoplasmic mislocalization, has established roles in RNA splicing, miRNA processing, and autophagy regulation – processes known to deteriorate with age. Importantly, missense mutations in EWSR1 cause cytoplasmic aggregation and RNA metabolism defects in ALS/ FTD patients [49,50], similar to FUS and TDP-43. Its age-related cytoplasmic accumulation in our data suggests EWSR1 may represent an underexplored molecular link between physiological aging and ALS/FTD-related pathology. Whether differentially mislocalized RBPs require tailored therapeutic strategies remains to be clarified and will necessitate future studies aimed at disentangling shared and subtype-specific NCT mechanisms.

Although aged fibroblasts and ALS lines both exhibit nuclear remodelling, the extent and pattern of RBP redistribution differs between conditions, suggesting disease-specific thresholds of transport dysfunction. This reflects the notion that aging and disease-related stressors share common pathways but differ in severity: whereas aging leads to gradual NCT deterioration and reduced transport efficiency, ALS-related mutations exacerbate these defects, ultimately overwhelming the nuclear transport system. Additionally, the shuttle assay uncovered a novel generalized NCT dysfunction in FUS-ALS, expanding the established paradigm beyond selective FUS mislocalization resulting from mutations in its NLS [5,51]. In C9orf72-ALS, by contrast, the broad redistribution of hnRNPA2B1, TDP-43, SFPQ, TAF15 and TIAR with preserved FUS localization is far broader than the selective defect of FUS-ALS (single protein NLS disturbed), although it involves a partly different set of RBPs than in physiological aging. This would be compatible with the direct interference of repeat RNA and dipeptide repeat proteins with the transport machinery [9,10], which disrupts transport globally rather than targeting a single cargo (disease with general disturbance of NPC). Cytoplasmic accumulation of RBPs is a prerequisite for stress granule assembly, and the stress granule persistence, demonstrated in FUS- and C9orf72-ALS models [38,52], may therefore be a consequence of the RBP mislocalization described here rather than an independent insult. As noted above, TNPO3 was itself redistributed to the cytoplasm in aged fibroblasts, and transport factors can in turn be sequestered into stress granules [53], although our data do not address granule dynamics directly. Notably, nuclear import receptors act not only as transporters but also as chaperones that prevent and reverse aberrant phase transitions of RBPs with prion-like domains [54], so that their redistribution may have consequences beyond reduced import capacity. Collectively, these findings support a model in which both aging and ALS impair NCT, with ALS introducing additional pathological factors such as mutant RBPs or repeat-derived species that place additional burden on the nuclear and cytoplasmic transport machinery beyond the extent observed in physiological aging. Such an age-associated loss of nuclear RBP retention may also contribute to the frequent occurrence of TDP-43 co-pathology alongside other proteinopathies in the aging brain [55]. This offers insight into how shared remodelling events can result in divergent outcomes depending on disease context and emphasizes the need to dissect export machinery vulnerability in both scenarios.

While fibroblasts are not neuronal cells, our findings align with recent studies in iPSC-derived motor neurons, directly programmed neurons and post-mortem ALS tissue, which reveal widespread RBP mislocalization and NCT impairment [36,45,56]. Fibroblasts provide a tractable and genetically stable model for studying aging-related changes in proteostasis, as they can be obtained from donors of all ages and cultured without further (genetic) manipulation. They become even more informative when combined with tools such as the AgeScore metric [19]. The conservation of RBP redistribution phenotypes in this system suggests that aging-associated NCT decline may predispose postmitotic neurons to degeneration by undermining RNA homeostasis and protein quality control. Nevertheless, the specific vulnerabilities of motor neurons including their morphology, their high metabolic and axonal transport demands, as well as their dependence on local mRNA translation could amplify the effects of NCT defect and explain their selective degeneration in ALS.

Taken together, these results demonstrate two key findings. First, the pattern of RBP mislocalization depends on the level at which nucleocytoplasmic localization is compromised: physiological aging affects several ALS-associated RBPs (FUS, SFPQ, hnRNPA2B1, EWSR1 and TDP-43) but not all (TAF15 and TIAR); a primary defect of the nuclear envelope (HGPS) recapitulates and broadens this pattern; a defect of the NPC (C9orf72-ALS) affects a similarly broad but partly different set; and a defect confined to the NLS of a single cargo (FUS-ALS) affects FUS alone. Second, general transport capacity is reduced across all of these conditions. This is most apparent in FUS-ALS, where a lesion restricted to the targeting signal of one protein is nonetheless accompanied by a generalized NCT defect, indicating secondary effects on the transport system itself, consistent with the altered nuclear pore composition reported in FUS-ALS models [7].

Future studies should aim to dissect the molecular determinants of RBP transport selectivity, the role of nuclear envelope integrity in export dynamics, and the therapeutic potential of restoring NCT. Small molecules that stabilize nuclear pores or enhance transport receptor function represent promising strategies to mitigate proteostasis failure in both aging and disease. Our findings establish NCT dysfunction as a convergent mechanism linking aging and neurodegeneration, highlighting NCT restoration as a promising therapeutic strategy, not only as a treatment for ALS, but also as a means to slow age-related functional decline in the nervous system.

## Acknowledgments

We thank Reymond Sutandy and Christian Münch from the Institute of Molecular Systems Medicine, Goethe University Medical School, Frankfurt, Germany, for performing the mass spectrometry measurements and cluster analysis of the proteomic data. We are grateful for their valuable advice and expert guidance throughout this study. We thank all donors and patients for contributing to this study. We thank The Progeria Research Foundation Cell and Tissue Bank for providing the HGPS fibroblast cell lines HGADFN003, HGADFN178 and HGADFN188. The authors would like to acknowledge Uta Naumann and Jette Abel for their assistance in supporting our experiments. We would also like to extend our gratitude to BioRender.com, which we used to design the graphical abstract and figures. We thank Jeffrey Rothstein for providing the NLS-tdTomato-NES plasmid (Addgene plasmid #112579), Didier Trono for providing the psPAX2 plasmid (Addgene plasmid #12260) and Akitsu Hotta for providing the VSV-G plasmid (Addgene plasmid #138479).

## Data Availability Statement

The datasets generated and analyzed in this study are available from the corresponding author upon reasonable request. Raw mass spectrometry data will be made publicly available upon publication. The analyzed proteomic data of fractionated samples and results of the enrichment analyses are provided in the supplementary Table 3.

## Author Contributions

AVJ designed and analyzed the study, performed experiments, and prepared the figures and tables. CH performed part of the analyses. BS and MK performed experiments and analyses underlying the preparation of the tables and figures. AH provided resources and funding. AVJ, CH and AH drafted the manuscript. All authors made a substantial, direct and intellectual contribution to the work, read and approved the final version of the manuscript, and approved it for publication.

