## Supplementary Figures and Table 1 + 2 for "Age-Dependent Nuclear to cytoplasmic Redistribution of RNA-Binding Proteins Links Aging to ALS Pathogenesis"

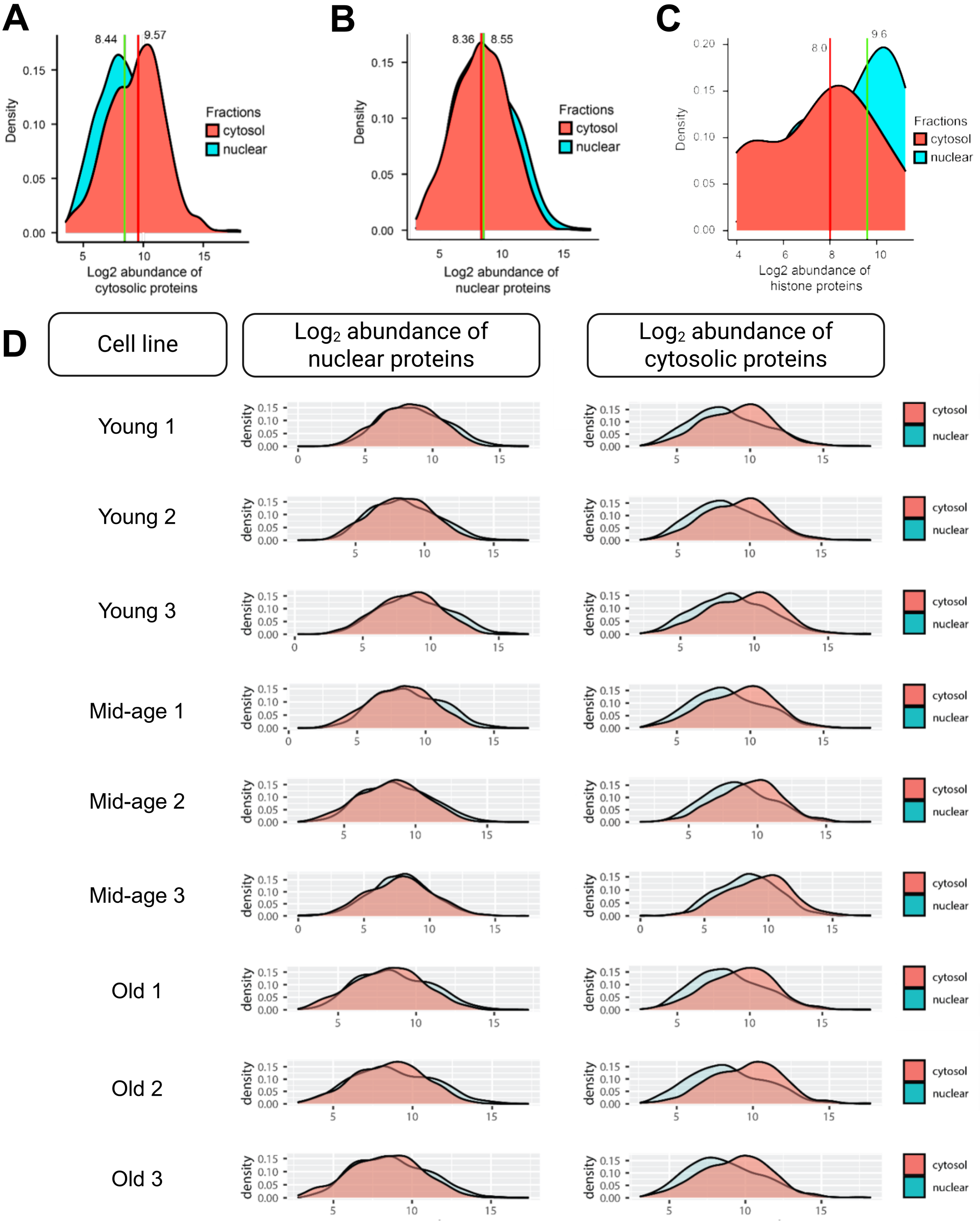



**Supplementary Figure 1: Validation of subcellular fractionation efficiency by proteomics enrichment analysis. (A-C)** Density distribution plots of $\log_2$ protein abundance in cytosolic (red) and nuclear (cyan) fractions showing enrichment of **(A)** cytosolic proteins (GO: cytosol), **(B)** nuclear proteins (GO: nucleoplasm), and **(C)** histone proteins as nuclear markers. Median values are indicated. **(D)** Consistent fractionation quality across young, mid-age, and old fibroblasts.

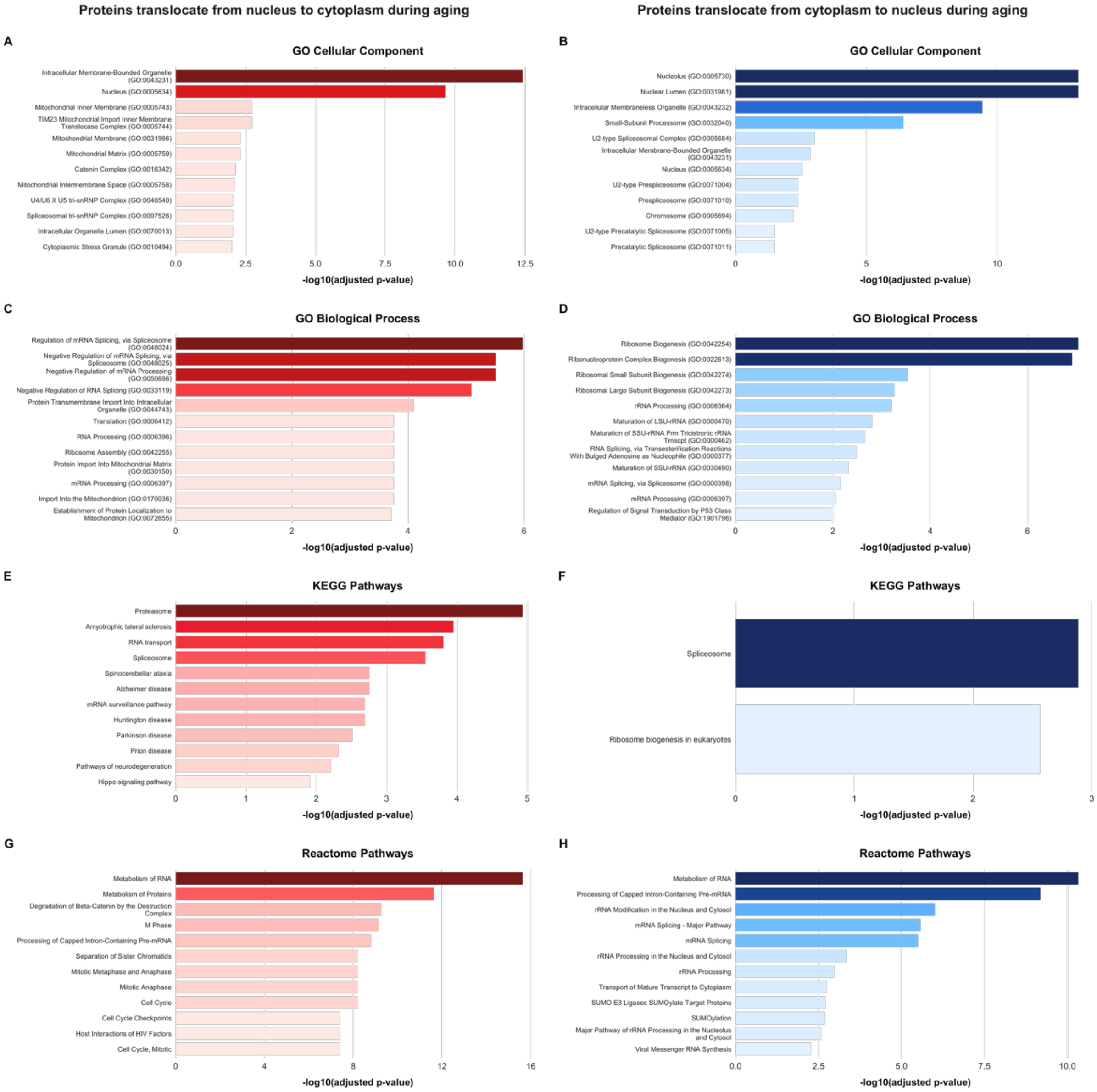


**Supplementary Figure 2: Aging induces nuclear to cytoplasmic redistribution of proteins linked to RNA metabolism and neurodegeneration. (A–H)** Gene Ontology (GO), KEGG, and Reactome pathway enrichment analyses of proteins shifting localization during aging. **(A, C, E, G)** Nucleus to cytoplasm translocating proteins are enriched for nuclear components (A), RNA processing and splicing regulation (C), neurodegeneration pathways including ALS (E), and RNA metabolism (G). **(B, D, F, H)** Cytoplasm to nucleus translocating proteins are enriched for nuclear compartments and spliceosomal complexes (B), ribosome biogenesis and RNA processing (D), spliceosome and ribosome biogenesis pathways (F), and RNA processing/modification (H). Bar length represents $-\log_{10}$(adjusted p-value); FDR $< 0.05$.

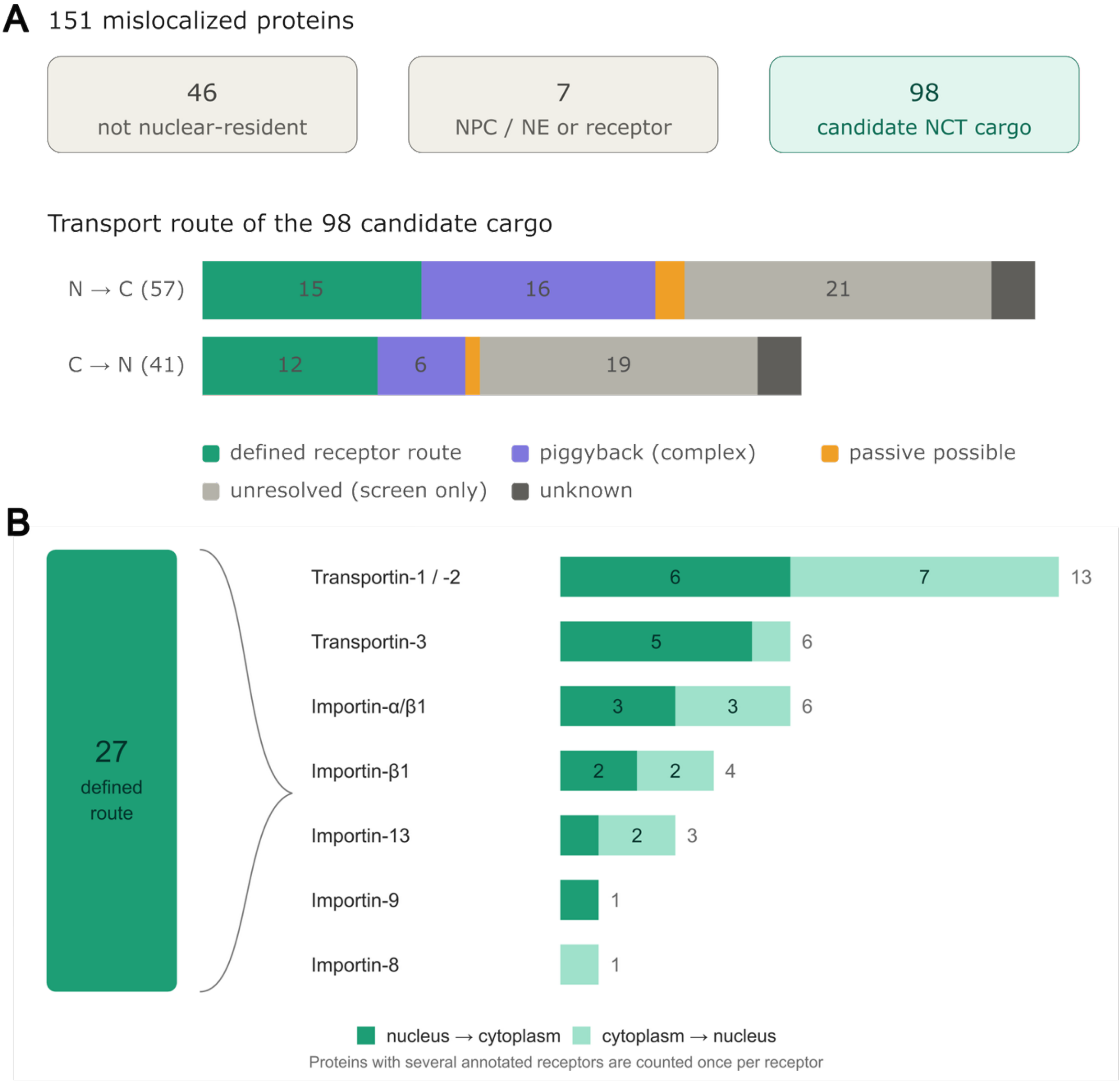


**Supplementary Figure 3: Transport route annotation of the proteins mislocalized during aging.** (A) Triage of all 151 mislocalized proteins into proteins resident in other compartments, components of the NPC, nuclear envelope or transport receptors themselves, and candidate NCT cargo, and transport route of the resulting 98 candidate cargo, shown separately for each direction (N → C, nuclear to cytoplasmic; C → N, cytoplasmic to nuclear). (B) Receptor breakdown of the 27 cargo proteins with a defined route. Proteins with more than one annotated receptor are counted once per receptor, so the sum exceeds 27; Transportin-1 and Transportin-2 are merged. The complete annotation with evidence level and source for each protein is provided in Suppl. Table 5.

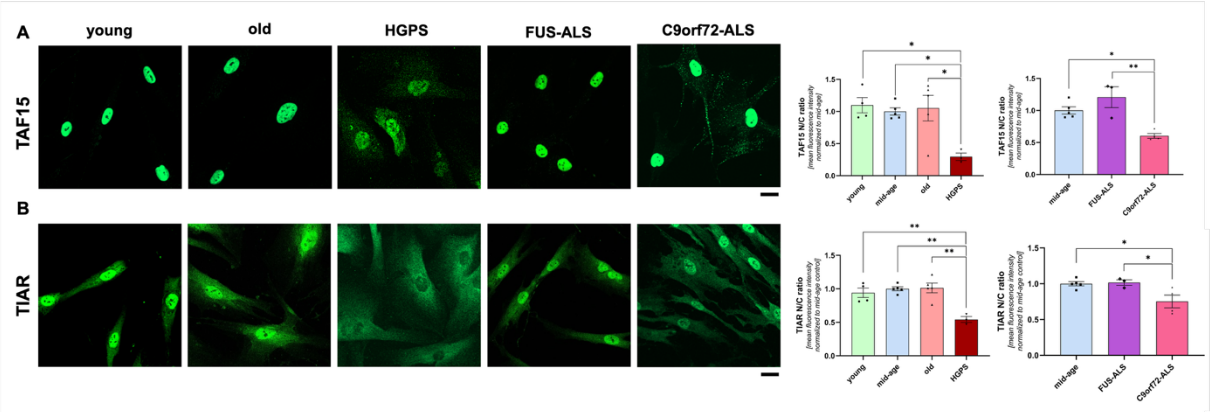


**Supplementary Figure 4: TAF15 and TIAR localization is preserved during physiological aging but altered in HGPS and C9orf72-ALS fibroblasts. (A, B)** Representative immunofluorescence images (left) and quantification of nuclear-to-cytoplasmic (N/C) ratios (right) for TAF15 (A) and TIAR (B) in young, mid-age, old, HGPS, FUS-ALS, and C9orf72-ALS fibroblasts. Scale bar = 20 μm. Both proteins remained predominantly nuclear across all age groups and in FUS-ALS fibroblasts, whereas N/C ratios were significantly reduced in HGPS and C9orf72-ALS cells. Data are normalized to mid-age controls and presented as mean ± SEM. Statistical significance was determined using one-way ANOVA with Tukey’s post hoc test for normally distributed data and Kruskal-Wallis test with Dunn’s post hoc test otherwise; *$p < 0.05$, **$p < 0.01$.

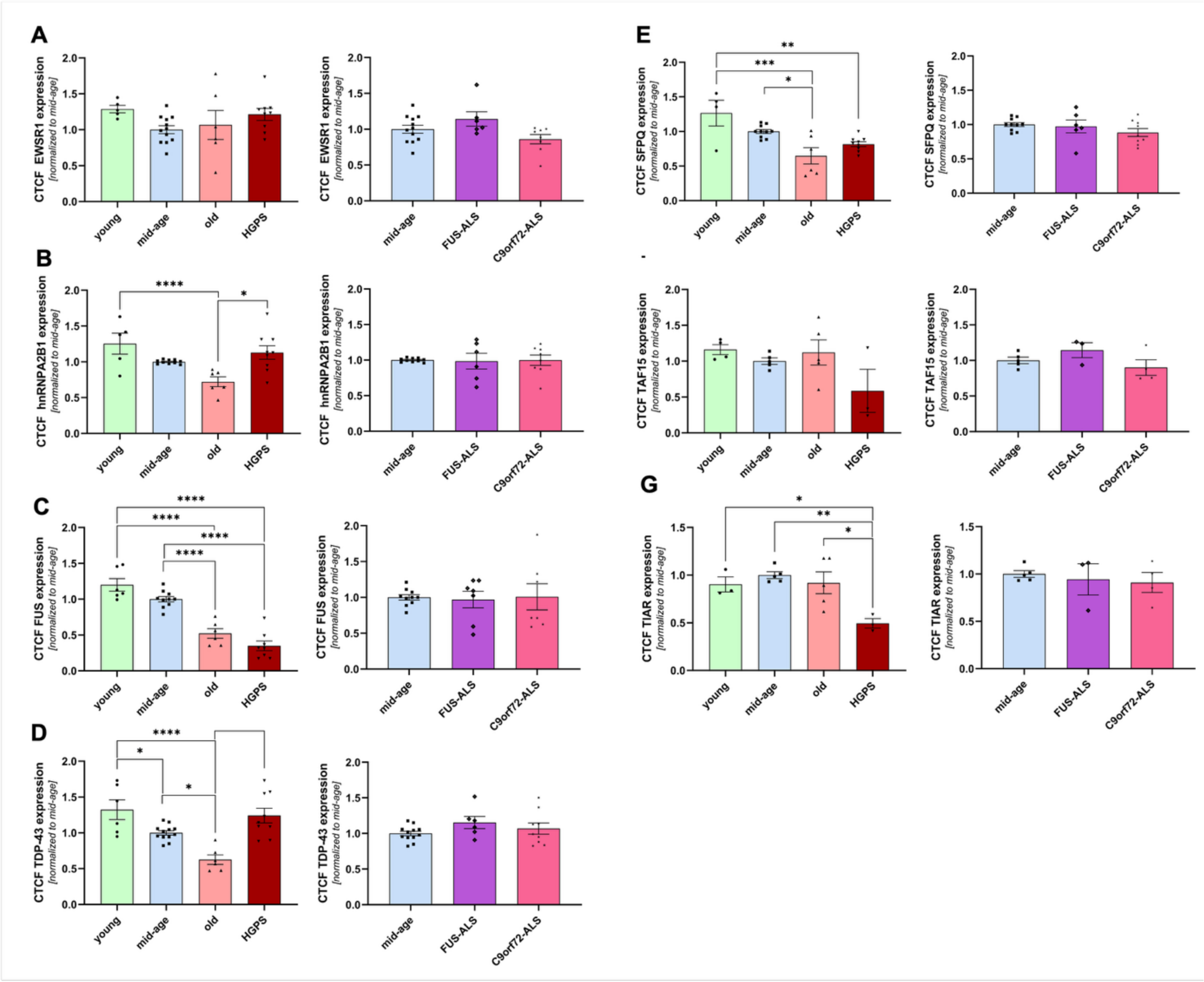



**Supplementary Figure 5: Total RBP expression is reduced during physiological and accelerated aging but preserved in ALS fibroblasts. (A–G)** Quantification of corrected total cell fluorescence (CTCF), normalized to total cell area, for EWSR1 (A), hnRNPA2B1 (B), FUS (C), TDP-43 (D), SFPQ (E), TAF15 (F), and TIAR (G) in young, mid-age, old, HGPS, FUS-ALS, and C9orf72-ALS fibroblasts. Expression of hnRNPA2B1, FUS, TDP-43, and SFPQ was significantly reduced in old fibroblasts, with FUS, SFPQ, and TIAR additionally decreased in HGPS cells. No significant differences were detected between mid-age controls and FUS- or C9orf72-ALS fibroblasts for any of the proteins analyzed. Data are normalized to mid-age controls and presented as mean ± SEM. Statistical significance was determined using one-way ANOVA with Tukey’s post hoc test for normally distributed data and Kruskal-Wallis test with Dunn’s post hoc test otherwise; $*p < 0.05$, $**p < 0.01$, $***p < 0.001$, $****p < 0.0001$.

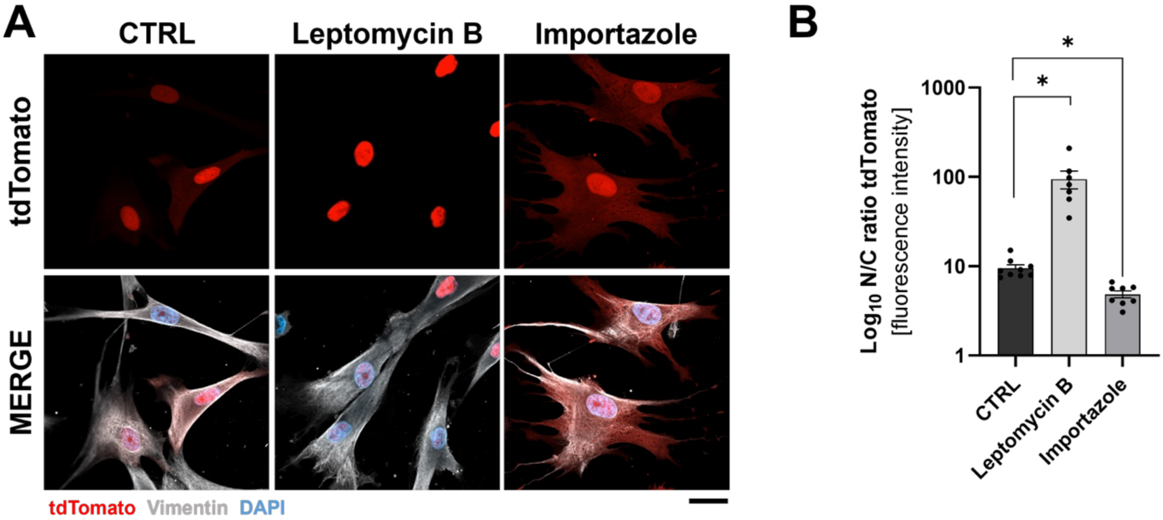


**Supplementary Figure 6: Shuttle assay validation by export and import inhibitors. (A)** tdTomato distribution in young and mid-aged fibroblasts without treatment (CTRL), with export inhibitor Leptomycin B, or import inhibitor Importazole. **(B)** tdTomato N/C ratios increased with Leptomycin B and decreased with Importazole, confirming the assay’s sensitivity and specificity. Data are presented as mean ± SEM; statistical significance was determined by using Kruskal–Wallis test with Dunn’s post hoc test; *$p < 0.05$. Scale bar = 20 μm.

**Supplementary Table 1:** Reagents and Materials

| Reagent/ Material | Company and order number |
| --- | --- |
| **Dulbecco’s Modified Eagle Medium (DMEM-GlutaMAX)** | ThermoFisher Scientific, #10569010 |
| **Fetal bovine serum (FBS superior)** | ThermoFisher Scientific, #10270106 |
| **Penicillin/streptomycin (100 µg/mL)** | Fisher Scientific, #15140-122 |
| **Trypsin-EDTA (0.25%)** | Thermo Fisher Scientific, #25200-056 |
| **NP-40** | abcam, #ab142227 |
| **SDS** | Carl Roth, # 2326.2 |
| **TCEP** | Sigma, #C4706-2G |
| **CAA** | Thermo Fisher Scientific, #C0267 |
| **Protease inhibitor cocktail** | Roche, # 04693124001 |
| **Pierce Protein-Free T20 (TBS) Blocking Buffer** | Thermo Fisher Scientific, #3757 |
| **DAPI Fluoromount-G** | Southern Biotech, #0100-20 |
| **Lipofectamin™2000** | Invitrogen™, # 11668027 |
| **Polybrene** | Sigma-Aldrich, #H9268 |
| **Leptomycin B** | Merck, #L2913 |
| **Importazole** | Master of Bioactive Molecules, #HY-101091 |
| **75 $cm^2$ culture flasks** | Fisher Scientific, #658175 |
| **8-well µ-slide** | ibidi, #80806 |

**Supplementary Table 2:** Primary and secondary antibodies used for IF stainings.

| Antibody | Company and order number | Dilution |
| --- | --- | --- |
| ***Anti-Vimentin*** | Sigma Aldrich, #PA1-16759 | 1:500 |
| ***Anti-TIAR*** | BD Bioscience, #610352 | 1:200 |
| ***Anti-FUS*** | Sigma Aldrich, AMAB90549 | 1:2.000 |
| ***Anti-TDP43*** | proteintech, 10782-2-AP | 1:250 |
| ***Anti-SFPQ*** | Abcam, ab38148 | 1:200 |
| ***Anti-TAF15*** | Abcam, ab134916 | 1:500 |
| ***Anti-EWSR1*** | Thermo Fisher Scientific, #MA5-24791 | 1:200 |
| ***Anti-hnRNPA2B1*** | Thermo Fisher Scientific, # HPA065537 | 1:200 |
| ***Goat anti-Chicken IgY (H+L) Secondary Antibody, Alexa Fluor™ 647*** | Thermo Fisher Scientific, #A-21449 | 1:500 |
| ***Goat anti-Mouse IgG (H+L) Highly Cross-Adsorbed Secondary Antibody, Alexa Fluor™ 488*** | Thermo Fisher Scientific, #A-11029 | 1:500 |
| ***Goat anti-Rabbit IgG (H+L) Highly Cross-Adsorbed Secondary Antibody, Alexa Fluor™ 568*** | Thermo Fisher Scientific, #A-11036 | 1:500 |
